# Temporal binding continuum of human monoacylglycerol lipase revealed by real-time dual-nucleus NMR

**DOI:** 10.64898/2026.12.17.773985

**Authors:** Sergiy Tyukhtenko, Yurii Moroz, Alexandros Makriyannis

## Abstract

Human monoacylglycerol lipase (hMGL), a therapeutic target for pain and neurological disease, terminates endocannabinoid signaling by hydrolyzing 2-arachidonoylglycerol. Whether ligand-binding phases form one continuous, mechanistically interdependent process has remained unresolved. Here, real-time dual-nucleus (^1^H/^19^F) NMR provides the first continuous, atomic-resolution observation of this trajectory within a single experiment, synchronously tracking hydrogen-bonding changes involving the catalytic triad and regulatory lid domain alongside ligand-bound conformational evolution during hMGL engagement by allosteric modulator Z9182. The progression extends from an encounter complex forming within minutes, through Slow-Onset Binding (SOB) and an approximately 50-hour Time-Dependent Binding (TDB) phase, to a kinetically trapped Tight Binding (TB) state persisting for weeks. We demonstrate that SOB, TDB, and TB are sequentially connected, interdependent phases of a single binding event. These observations establish the Temporal Binding Continuum (TBC), in which signaling, structure, and thermodynamics, observed by NMR, co-evolve with an independently confirmed kinetic consequence, at a timescale matching pharmacological residence time. Reciprocal ligand-addition experiments reveal ligand-order-dependent conformational memory, distinct conformational trajectories, and quantifiable apparent free-energy asymmetry with no change in ligands’ intrinsic affinity. Together, these findings establish the TBC as a proof-of-concept framework and transferable methodology for mechanism-driven drug discovery, with implications for dosing intervals and orthosteric–allosteric drug sequencing.

## Introduction

Human monoacylglycerol lipase (hMGL) hydrolyzes 2-arachidonoylglycerol (2-AG), the step that terminates 2-AG signaling at CB1 and CB2 cannabinoid receptors^1,2^; crystal structures of the enzyme in its open (PDB 3HJU)^1^ and closed (PDB 3PE6)^22^ conformations have defined a lid domain whose closure over the active site is central to enzymatic regulation and to inhibitor design. Because of its central role in regulating endocannabinoid tone, hMGL remains an actively pursued target for pain, anxiety, and neuroinflammatory disease.

Beyond the orthosteric active site, allosteric communication to the catalytic core has previously been identified, proceeding through a discrete structural relay (Switch 1, centered on an Asp-197–His-54 hydrogen bond; Switch 2, centered on an Arg-57–His-272 exchange repositioning His-121; Fig. 1a)^3,4^ — the same relay engaged here by Z9182. These switches were defined through mutagenesis and static structural comparison, establishing that an allosteric-to-orthosteric pathway exists, but not how it operates dynamically — whether allosteric engagement triggers an abrupt conformational change or initiates a temporally extended process, a question requiring resolution of a broader uncertainty about how conformational cascades develop over time.

**Fig. 1.**
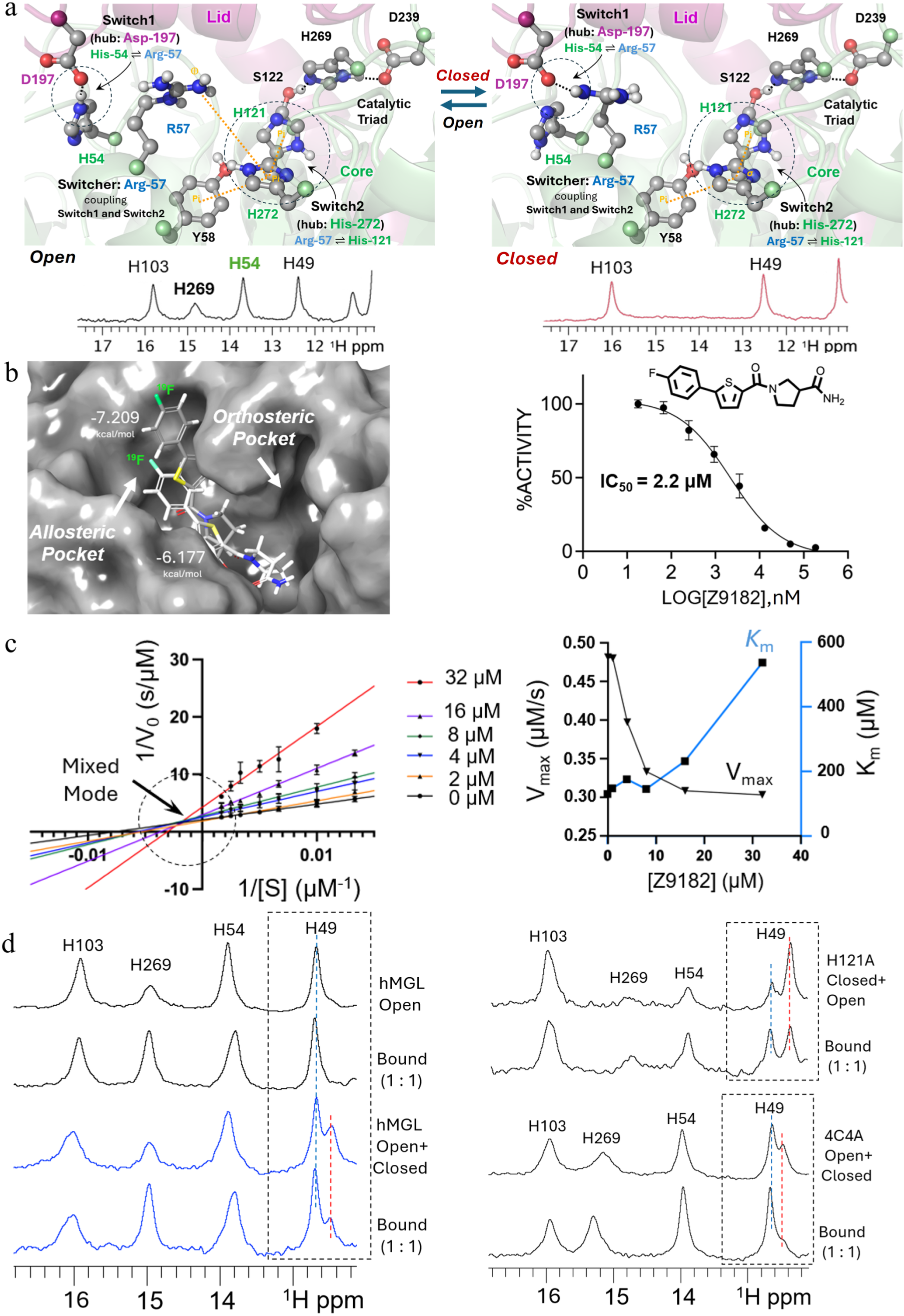
Structural and functional evidence establish Z9182 as an allosteric hMGL modulator. ***a***, Structural basis of the allosteric-to-orthosteric relay in hMGL. Left, open conformation (PDB 3HJU): a cation-π interaction between Arg-57 and His-272, together with an Asp-197–His-54 hydrogen bond, stabilizes the open state. Right, closed conformation (PDB 3PE6): Arg-57 flips away from His-272 and the Asp-197–His-54 hydrogen bond is broken, repositioning His-121 via a 180° imidazole ring flip and stabilizing the closed state; corresponding downfield ^1^H NMR spectra shown below each. Switcher, Arg-57, whose rotameric state couples Switch 1 and Switch 2. ***b***, Left, docking model of Z9182 (sticks; ^19^F label indicated) within the main hMGL binding cavity, predicting two energetically favorable poses distinct from the orthosteric pocket (docking scores of −7.209 and −6.177 kcal/mol). Right, fluorogenic dose-response curve for Z9182 (structure inset), yielding IC_50_ = 2.2 μM. ***c***, Left, double-reciprocal (Lineweaver-Burk) plot at six Z9182 concentrations (0–32 μM; color-coded), showing lines converging outside both axes (circled), diagnostic of mixed-mode inhibition. Right, concentration dependence of fitted V_max_ (black, decreasing) and K_m_ (blue, increasing). ***d***, Left, top: downfield ^1^H NMR spectra of hMGL prepared as a pure open conformer (“hMGL Open”), free and after addition of equimolar Z9182 (“Bound 1:1”). Left, bottom: the same experiment with hMGL prepared as a mixture of open and closed conformers in slow exchange on the NMR timescale (“hMGL Open+Closed”), distinguished by a well-resolved closed-form His-49 resonance (red dashed line) alongside the open-form position (blue dashed line); binding reduces, but does not eliminate, the closed-form signal, reflecting partial depletion of the closed population as the open⇌closed equilibrium shifts to replenish the bound open form. Right, top: the same experiment using the H121 mutant (“H121A Closed+Open”), whose equilibrium instead favors the closed form via a point substitution at the Switch 2 hub, reproducing the same open-form selectivity. Right, bottom: the same experiment using the 4C4A mutant (“4C4A Open+Closed”; all four cysteines substituted for alanine), which favors the open form via loss of redox-sensitive regulatory cysteines, reproducing identical open-form-selective behavior; both panels show the same His-49 markers as in the left panel.

The concept that ligand binding unfolds through connected kinetic phases, rather than as an instantaneous event, is well established in enzymology. Two-step, induced-fit kinetic models describe an initial, low-affinity encounter complex that slowly isomerizes into a tighter, longer-lived species, constituting one continuous binding pathway rather than independent processes^5^. This framework underlies the drug–target residence time paradigm, which reframes pharmacological potency in terms of the lifetime of the drug–target complex (1/k_off_) rather than equilibrium affinity alone, recognizing that this lifetime is shaped by slow conformational transitions within the target^6,7^. Structural and kinetic evidence for such a continuum has been reported for an antibody (SPE7)^8,9^ and, by direct NMR, for a serine hydrolase^10^, with the concept later generalized into an extended conformational-selection framework^11^. More recently, NMR studies have directly resolved a fast binding step followed by a slow conformational rearrangement for protein kinase A^12^, the nuclear receptor PPARγ^13^, and the receptor NTS1^14^. In each case, however, the phases were characterized as separate observables rather than followed as stages of one uninterrupted trajectory within a single experiment.

A related, but distinct, body of work addresses whether history-dependent behavior of this kind has been demonstrated before at all, though on markedly different timescales and for different molecular scenarios than examined here. Hysteretic enzymes, first defined by Frieden, directly exhibit a lag in catalytic response following a change in ligand concentration, reflecting a slow conformational transition, but this lag has been documented on second-to-minute timescales, triggered by a single ligand class acting across a catalytic cycle^15^. A related, explicitly named phenomenon, enzyme memory, was directly demonstrated by Ricard, Meunier and colleagues for monomeric wheat-germ hexokinase, in which the conformer populated after one catalytic turnover measurably biases the enzyme’s reactivity toward the next molecule of the same substrate, again on a timescale of seconds, and arising from repeated turnover of a single substrate class rather than from a one-time engagement by two pharmacologically distinct ligands^16^. Classical allosteric frameworks — the concerted (MWC) and sequential (KNF) models — provide a theoretical, equilibrium-based account of how ligand occupancy shifts a population between pre-existing conformational states, but neither was formulated to describe, nor has been used to directly demonstrate, a single continuous kinetic trajectory traceable in real time from initial encounter to a final locked state over an extended, non-equilibrium timescale^17,18^.

Despite this theoretical and structural foundation, direct experimental support for a binding trajectory of this specific kind — continuous, arising from a single engagement event, and traceable from initial encounter to a final locked state — has, in every instance, been reconstructed indirectly — from static structures solved at different soak times, from stopped-flow kinetics fit to multi-step models, or from endpoint binding assays performed after different pre-incubation periods. A binding trajectory that is directly observed, continuously, at atomic resolution, from initial encounter through to final kinetic lock-in within a single experiment, has not, to our knowledge, been reported.

Here, we use real-time dual-nucleus (^1^H/^19^F) NMR spectroscopy to continuously monitor hMGL following engagement by the allosteric modulator Z9182. We show that the encounter complex (SOB, forming within the ∼10-minute NMR dead time), a subsequent time-dependent conformational encoding phase (TDB, ∼50 hours, during which the His-54–Asp-197 and His-269 resonances evolve in synchrony), and a kinetically trapped closed state (TB, persisting for weeks) constitute a single, continuous temporal binding continuum (TBC), rather than three separately inferred kinetic steps. We adopt the acronyms SOB (Slow-Onset Binding), TDB (Time-Dependent Binding), and TB (Tight Binding) to signal their conceptual lineage to the classical enzymological categories^5,19^, while directly observing a transition those frameworks only presuppose: SOB is governed by classical equilibrium thermodynamics (K_d_ = k_off_/k_on_), whereas TDB marks the onset of a genuinely non-equilibrium regime, kinetically trapped before a new equilibrium can be established — with the Temporal Non-Return Point (TNRP) itself providing direct, operational evidence of this transition, rather than requiring it to be inferred^20,21^. Examined together, this same evidence reveals that signaling, structure, kinetics, and thermodynamics co-evolve as a single, causally connected process — three of these four dimensions captured directly within this one continuous NMR experiment, kinetics independently confirmed by a separate, orthogonal enzymatic assay — establishing both a conceptual framework and a transferable methodology. We further show that this continuum branches in a path-dependent manner depending on the order in which the allosteric and orthosteric sites are engaged, providing direct thermodynamic evidence for a form of conformational memory in hMGL, with implications for how allosteric and orthosteric ligands are sequenced in combination drug design. Restated in the vocabulary of pharmacology, this same discovery means residence time is not a fixed quantity extracted from a single dissociation curve, but the cumulative product of sequential, phase-specific kinetic barriers arising across SOB, TDB, and TB — a new conceptual framework for drug-target residence time, for which the present work provides direct, mechanistic proof of concept.

## Results

### A single lid-gated cavity contains two adjacent subpockets

The structural prerequisite for the TBC is the existence of two binding sites that are topologically adjacent, functionally orthogonal, and governed by a common structural element. The hMGL crystallographic record currently available — comprising 24+ independently solved, ligand-bound structures, alongside the apo enzyme — spans multiple, chemically diverse inhibitor-bound complexes, including both covalent and reversible inhibitors, none of which has ever revealed a second, binding-competent pocket. This analysis reveals a single, large interior binding cavity, approximately 25 Å in length, gated by the lid domain. In the open conformation (representative structure PDB: 3JW8), the cavity is fully accessible; in the closed conformation (PDB: 3PE6), an almost 180° counter-clockwise rolling motion of helix α4 (residues 166–178) gates entry to the binding pocket via a common lid-closure mechanism^22^.

Pocket-feature analysis showed that several of these structures exceeded the average reported values for known ligand-binding pockets^23^ (volume = 530 Å^3^, surface area = 319 Å^2^), raising the possibility that this single cavity comprises several subpockets, or even two separate binding sites. We selected the structure with one of the largest volumes (PDB 3JW8) as the docking template. To assemble a screening set of ligands, we selected the Enamine in-stock library (2.3 million compounds), among the largest and most structurally diverse single-source collections available at that time^24^. Virtual screening against this cavity — full details of which will be reported separately — identified compound Z9182 (full catalog identifier Z438019182; chemical name 1-(5-(4-fluorophenyl)thiophene-2-carbonyl)pyrrolidine-3-carboxamide; structure shown in Fig. 1b, right), a fluorinated candidate introduced to enable ^19^F-NMR detection, predicted to engage a distinct subpocket within the lid domain characterized by the region encompassing Leu-150, Asn-152, and Leu-241. Z9182 was subsequently selected for biophysical validation and mechanistic study.

### Docking and kinetics converge on an allosteric mechanism

Docking results predict that the fluorinated pyrrolidine carboxamide compound Z9182 binds to the adjacent site while not engaging the crystallographically well-characterized orthosteric site, with two energetically favorable binding poses identified at this site (Fig. 1b, left).

To test this prediction experimentally, we performed fluorogenic binding assays (Fig. 1b, right), yielding a potency range typical of allosteric modulators. Michaelis-Menten kinetic analysis further revealed a mixed inhibition mode (Fig. 1c): the double-reciprocal plot’s lines intersect at a point off both axes (Fig. 1c, left), indicating that Z9182 binds to both the free enzyme and the enzyme-substrate complex — a binding pattern incompatible with simple competition at the substrate-binding site itself. This is independently confirmed by the concentration-dependent behavior of the fitted parameters (Fig. 1c, right): both V_max_ decreases and K_m_ increases with increasing Z9182 concentration, a combined signature that pure competitive or pure non-competitive inhibition, which affect only one parameter each, cannot produce. Together, these functional signatures provide strong evidence for the existence of a distinct, allosterically-acting binding site; they cannot, however, establish whether this site is structurally adjacent to the orthosteric pocket or occupies an entirely separate location on the protein — kinetics reports on functional coupling to catalysis, not on spatial proximity. Resolving this question of adjacency requires direct structural evidence, obtained here through NMR analysis of conformational selection.

### ^1^H NMR reveals conformational selection of the open state

Because interconversion between the open and closed conformations of hMGL is slow on the NMR timescale, each conformer’s histidine side-chain resonances remain distinguishable — whether by disappearance or by a shift to a new, resolved position — rather than converging to a single, population-averaged signal^3,4^. This slow population exchange refers specifically to how long hMGL dwells in each conformational state, not to the intrinsic speed of the underlying gating motion itself. In the open conformer, four such resonances (Fig. 1a, left, bottom) are resolved in the 11–16 ppm region: His-103 (15.9 ppm), His-269 (14.9 ppm), His-54 (13.9 ppm), and His-49 (∼12.7 ppm)^3,4^. This slow-exchange regime allows both conformers to be resolved and quantified simultaneously within one spectrum, providing a direct, quantitative readout of conformational selection upon ligand binding.

Of these four resonances, two disappear upon formation of the closed state — His-269 through broadening beyond detection, and His-54 through rupture of its hydrogen bond to Asp-197 — while the other two, His-103 and His-49, persist but shift. In spectra representing a mixture of both conformers, His-269 and His-54 show correspondingly reduced intensity, tracking the diminishing open-form population; His-103 appears as an unresolved, asymmetric peak; and His-49 resolves into two distinct peaks, with the closed-form peak growing in intensity as the open-form peak diminishes. At full conversion to the closed state, only two symmetrical resonances remain, corresponding to His-103 and His-49 (Fig. 1a, right, bottom).

To confirm experimentally that the closed conformer is not a binding-competent state for hMGL inhibitors — as suggested by both the gated architecture of the interior cavity and the predicted binding pose — we compared the downfield ^1^H spectrum of hMGL prepared as a pure open conformer with the spectrum obtained after addition of equimolar Z9182 (Fig. 1d, left panel, top; all four experiments in Fig. 1d, including both mutants, used 100 µM hMGL with spectra averaged over 4 hours following ligand addition). Complex formation produced small, opposing shifts in two of the four resonances — His-54 shifted slightly upfield (from 13.88 to 13.80 ppm) and His-49 shifted slightly downfield (from 12.67 to 12.69 ppm) — while the His-103 lineshape was only slightly affected, with no significant shift, and His-269 showed only a minor chemical shift change, if any, but underwent selective and significant sharpening. Repeating this experiment with hMGL prepared as a mixture of open and closed conformers — distinguished by an additional, well-resolved resonance at 12.47 ppm assigned to closed-form His-49 (Fig. 1d, left panel, bottom) — reproduced the same spectral changes upon Z9182 addition, confirming that Z9182 engages the open conformer specifically regardless of whether the closed conformer is also present. The one difference was the closed-form His-49 resonance, which persisted at reduced rather than zero intensity, indicating that ligand binding to the open conformer depletes the open population, partially shifting the open⇌closed equilibrium to replenish it. To confirm this selectivity is not an artifact of the pure-open sample’s initial majority population, we performed two independent, mechanistically distinct controls: the H121 mutant, whose equilibrium favors the closed form through a point substitution at the Switch 2 hub (Fig. 1a), reproduced the same open-form selectivity despite its majority-closed starting population (Fig. 1d, right panel, top); and the 4C4A mutant (all four cysteines substituted for alanine), which favors the open conformation by eliminating the redox-sensitive regulatory cysteines noted above, reproduced identical behavior (Fig. 1d, right panel, bottom), confirming independence from cysteine redox status. Together, these two mutants — perturbing the open⇌closed equilibrium through unrelated molecular mechanisms in opposite directions — provide mechanism-independent evidence that Z9182’s preference for the open conformer is a robust, general property of this interaction. Beyond this global selection, the selective sharpening of His-269 — unaccompanied by a comparable chemical shift change — further points to a local conformational selection process within the catalytic triad: in the free enzyme, His-269 likely samples a distribution of closely related microconformations in intermediate exchange, and Z9182 binding narrows this ensemble to a single, well-defined state without altering its average position. Because these four resonances arise from distinct components of the active-site/lid-gating machinery — the catalytic triad (His-269), the oxyanion hole loop (His-49), the Asp-197-centered Switch 1 (His-54), and a structural core region (His-103) — their coordinated, conformation-selective response demonstrates that Z9182 is allosterically coupled to this gating network. Since the crystallographic record consistently shows unoccupied cavity space beyond each bound ligand, with no alternative site available, Z9182 must engage this same cavity directly — a conclusion reinforced by the mixed inhibition kinetics established above, which are inconsistent with simple competitive inhibition at the orthosteric site. Structural, kinetic, and conformational evidence therefore converge independently: the single-cavity constraint eliminates any alternative binding site, the kinetics indicate a non-competitive binding mode, and the NMR demonstrates allosteric coupling to the cavity’s own gating network — together satisfying the structural prerequisite for the temporal binding continuum: two binding sites that are topologically adjacent, functionally orthogonal, and governed by a common structural element.

### ^19^F NMR reveals time-dependent, multi-state binding

Preliminary ^19^F NMR validation of this virtually identified hit pointed toward time-dependent binding, prompting a full temporal characterization of how Z9182 binding unfolds over time. We used real-time, ligand-observed ^19^F NMR — tracking the fluorine label on Z9182 itself — to acquire spectra at defined time points following mixing of hMGL (150 µM, tris(2-carboxyethyl)phosphine (TCEP)-reduced, >95% open form) with equimolar Z9182 (150 µM) (Fig. 2). The TCEP-controlled condition held the enzyme’s conformational background stable throughout, ensuring that spectral changes reflect the ligand-driven cascade rather than the intrinsic open⇌closed equilibrium characterized above. The free-ligand resonance disappeared within the NMR dead time (∼10 minutes after mixing), showing that the initial encounter complex is fully formed before the first 4-hour averaged spectrum can be acquired (Fig. 2a). Each subsequent ^19^F spectrum was accumulated over consecutive 4-hour acquisition windows (only the first and even-numbered spectra are shown in Fig. 2b); the first of these (0–4 h) showed unresolved resonances corresponding to transient intermediates, with not yet resolved final individual binding poses (Fig. 2a,b). This broad, enzyme-associated envelope, already shifted from the free-ligand resonance, also displayed substantially increased linewidths (Fig. 2a), consistent with restricted rotational mobility upon association with the approximately 34.1 kDa hMGL and the resulting contribution to transverse relaxation, with additional broadening arising from intermediate exchange between free and enzyme-bound environments. Subsequent spectra show these broad resonances progressively resolving into two distinct peaks, Pose1 and Pose2 — a transition directly visible in the stacked spectral series (Fig. 2a,b) and consistent with slow interconversion on the ^19^F NMR chemical-shift timescale; their intensity ratio evolved toward 1:1 by the ∼50-hour TNRP, consistent with a multi-state binding equilibration in which multiple ligand-bound conformers interconvert and approach a stable population ratio^25^, providing independent spectroscopic reporters for the relative contributions of each pose throughout TDB. This progressive sharpening differs fundamentally from the local conformational narrowing observed for His-269: here, the initially broad envelope arises from multiple transient species in fast-to-intermediate exchange, and its resolution into two sharp peaks reflects slowing exchange as the system approaches the TNRP. This time-dependent behavior directly confirms the two energetically favorable binding poses predicted by docking (Fig. 1b, left), consistent with the characteristic binding mechanism of allosteric modulators. At the TNRP, the rate of spectral evolution decreases sharply: the same Pose1 and Pose2 peaks persist into the TB phase (Fig. 2c), now evolving only slowly over the following weeks, remaining in slow exchange and confirming a high kinetic barrier to interconversion consistent with kinetic trapping. In some experiments, this ratio showed a further, slow drift toward Pose2 at later TB timepoints, though this trend was not consistently observed across all replicates. The protein-observed (^1^H) NMR downfield spectrum for this sample confirms that hMGL has reached the Committed Closed form, with Z9182 conformationally trapped, at ∼500 h of TB-phase incubation (Fig. 2c), with only two peaks now remaining in the downfield region, as discussed further below.

**Fig. 2.**
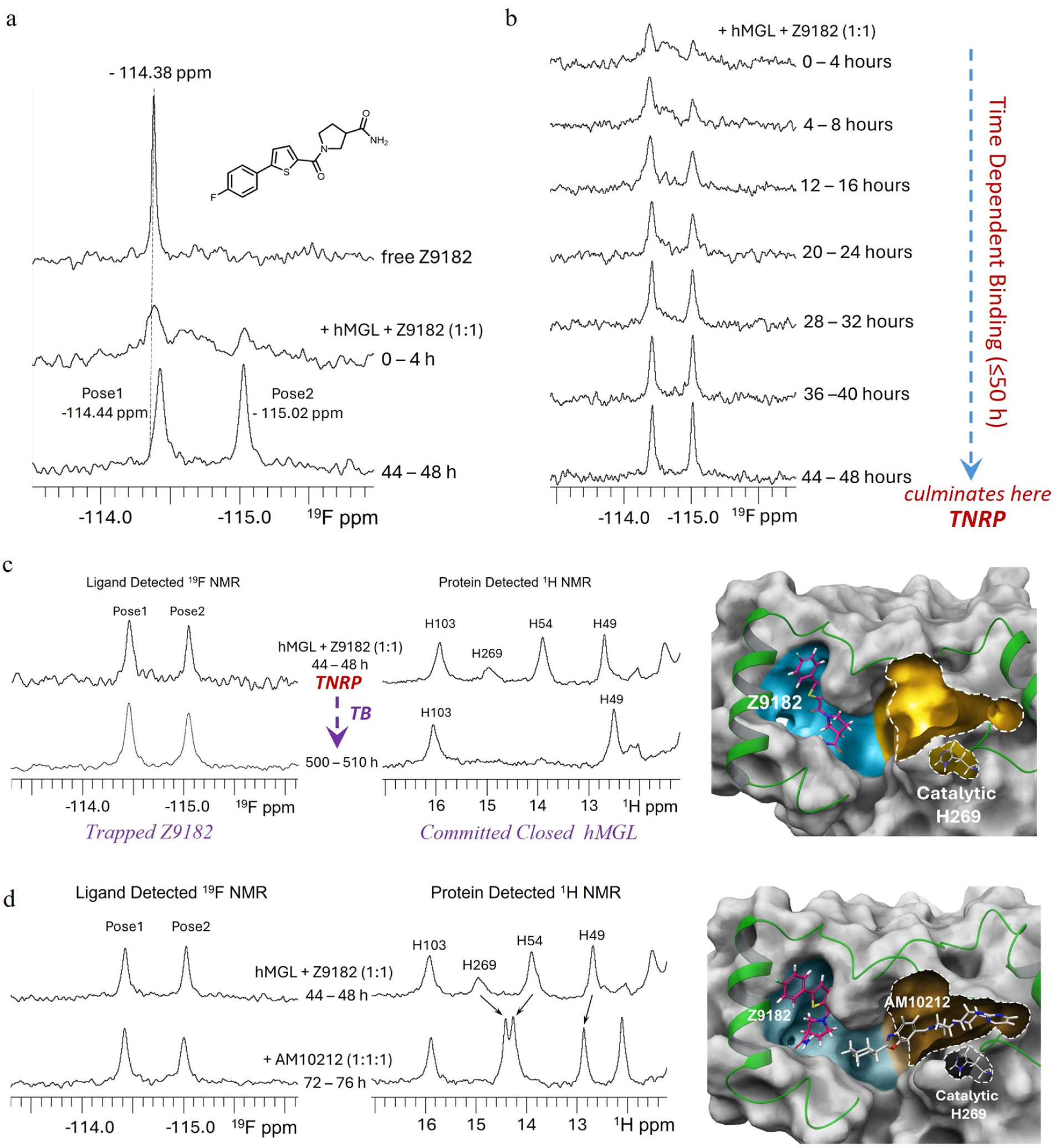
Real-time ^19^F NMR and selected ^1^H NMR time points reveal the time-dependent, multi-state conformational progression of Z9182 binding to hMGL. ***a***, ^19^F NMR spectra of free Z9182 (top; single resonance at −114.38 ppm; chemical structure inset), and of the hMGL–Z9182 complex (1:1) at 0–4 h (middle; unresolved, broadened envelope) and 44–48 h (bottom; resolved into Pose1 and Pose2 resonances at −114.44 and −115.02 ppm, respectively). ***b***, Stacked series of ^19^F spectra from the same real-time monitoring, shown at selected time points from a continuous series of 12 consecutive 4-hour spectra acquired over the full 0–48 h window; the final spectrum (44–48 h) corresponds to the TNRP. ***c***, Ligand-detected (^19^F, left) and protein-detected (^1^H downfield, right) spectra compared at the TNRP (44–48 h) and after extended TB-phase incubation (500–510 h, a longer acquisition window used to improve signal-to-noise at this late timepoint), alongside a structural model of Z9182 docked into the allosteric pocket, adjacent to the orthosteric site harboring the catalytic residue His-269 (PDB 3JW8). ***d***, Ligand-detected (^19^F, left) and protein-detected (^1^H downfield, right) spectra of hMGL–Z9182 (1:1) before (44–48 h) and after (72–76 h) addition of AM10212 (1:1:1), with arrows indicating the direction of chemical shift change for His-269, His-54, and His-49 upon AM10212 binding, alongside a structural model of Z9182 docked into its adjacent allosteric sub-pocket within the experimentally determined binary AM10212–hMGL complex (PDB 3PE6), with AM10212 shown in stick representation occupying the orthosteric pocket. TNRP, Temporal Non-Return Point; TDB, Time-Dependent Binding; TB, Tight Binding.

Synchronous, dual-nucleus detection of both ligand and enzyme at matched time points throughout TBC offers a further, independent structural proof of allosteric-site occupancy. We added the potent, reversible orthosteric inhibitor AM10212 — crystallographically characterized as “Compound 1” (2-cyclohexyl-6-{[3-(4-pyrimidin-2-ylpiperazin-1-yl)azetidin-1-yl]carbonyl}-1,3-benzoxazole)^22^, synthesized and characterized in-house (IC_50_ ∼ 10 nM) — to this sample at the end of the TDB phase (TNRP), followed by 24 h further incubation (Fig. 2d). The ^19^F chemical shifts of Z9182 were unchanged by this addition, with a minor broadening of the resonances — directly demonstrating that Z9182 remains bound, undisplaced, in its own allosteric pocket, consistent with a subtle allosteric perturbation from AM10212 occupancy at the adjacent orthosteric site. Simultaneously, the resulting ^1^H downfield pattern precisely matched that of the independently characterized AM10212–hMGL complex, confirming that AM10212 had correctly and fully occupied its own orthosteric site. Together, these two simple, independent 1D spectra provide direct structural evidence for genuine, non-competitive co-occupancy of both ligands within the single hMGL binding cavity — each residing in its own, separate sub-pocket — with direct relevance to combinatorial therapeutic strategies. This single-timepoint result establishes that ligand- and protein-observed nuclei report independently and complementarily on the same binding event — a principle extended below into a continuous, synchronous dual-nucleus time course capable of resolving the boundaries between the interdependent temporal binding phases themselves. Overall, these observations resolve the complete temporal architecture of Z9182 binding to the allosteric pocket into three kinetically distinct phases — SOB, TDB, and TB.

### Dual-nucleus NMR synchronously tracks ligand and protein

Building on this single-timepoint proof of principle, the time-dependent binding detected by ^19^F NMR strongly suggests that the same underlying event should be synchronously observable from the protein’s own perspective, since the ligand and protein necessarily report on one and the same physical binding process. We therefore designed a parallel experiment, applying the same 4-hour detection interval used for ^19^F to monitor the protein’s downfield ^1^H resonances, and ultimately combined both channels into a single, synchronous dual-nucleus NMR experiment (Fig. 3a). Here, “synchronous” refers to both nuclei being monitored from the same batch of protein under identical conditions and matched time points, rather than a single, simultaneous acquisition; ^19^F and ^1^H spectra were necessarily recorded on separate spectrometers. TCEP was maintained throughout the full time course, holding the lid domain regulatory cysteines (Cys-201 and Cys-208) in their reduced, free-thiol state and preventing oxidation to sulfenic, sulfinic, or sulfonic acid forms, confirming that the observed spectral changes reflect allosteric modulation specifically, not redox drift.

**Fig. 3.**
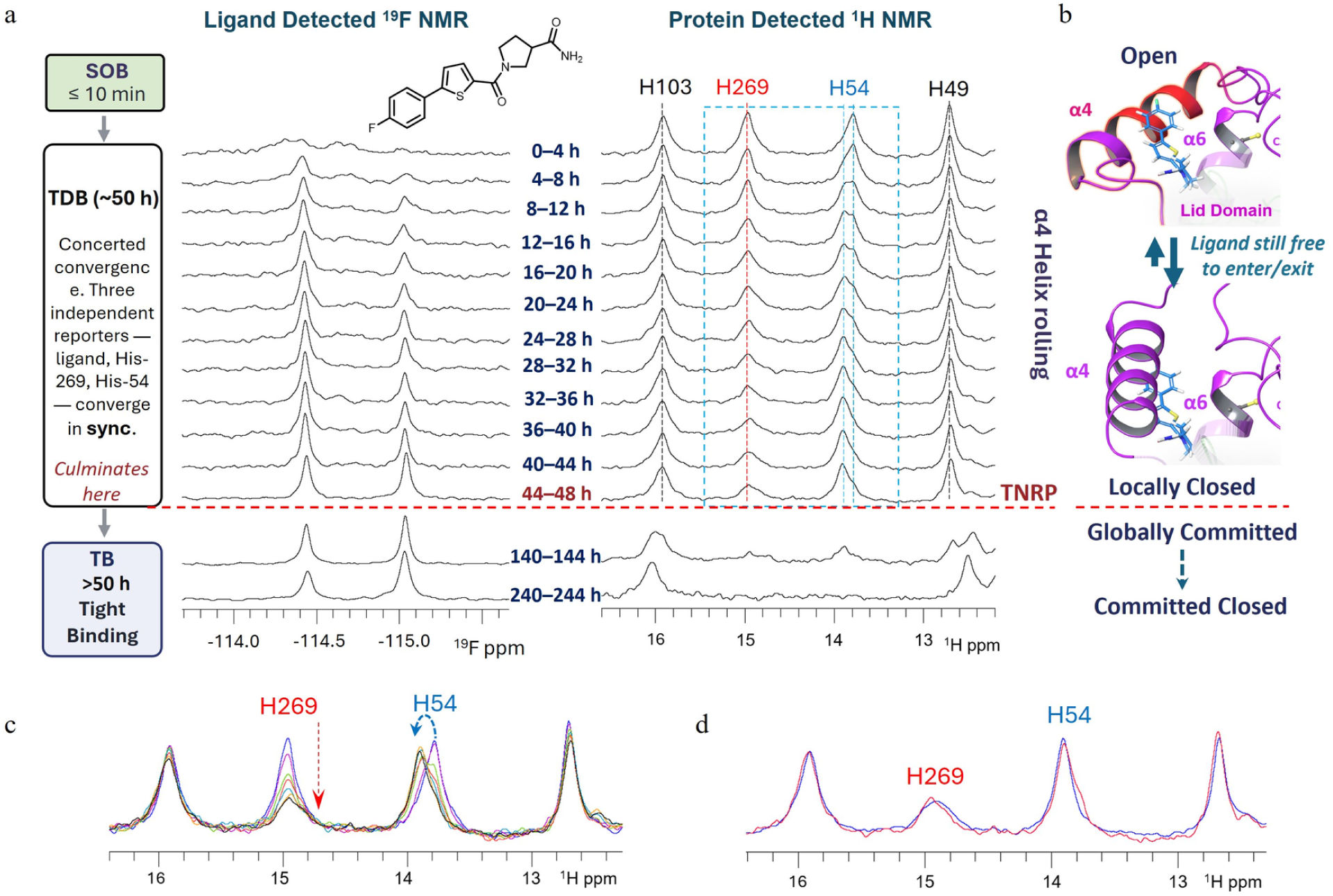
Synchronous dual-nucleus NMR resolves a single, concerted conformational reorganization during TDB and the following TB phase. ***a***, Left, schematic summary of the SOB→TDB→TB phase progression, highlighting that the three independent reporters — ligand, His-269, and His-54 — converge synchronously, culminating at the TNRP. Ligand-detected (^19^F, left) and protein-detected (^1^H downfield, right) spectra of the hMGL–Z9182 complex (1:1, 150 µM each), acquired synchronously at matched 4-hour intervals across 12 consecutive windows spanning 0–48 h; both channels continue to be monitored beyond the TNRP, with representative TB-phase spectra shown at 140–144 h and 240–244 h, extending to TB-phase completion. Four downfield ^1^H resonances (His-103, His-269, His-54, His-49) are tracked throughout; His-269 and His-54 are highlighted as the two probes showing continuous, time-dependent change through TDB, culminating in their disappearance by the end of TB. ***b***, Schematic of the structural mechanism linking the open and closed lid conformations via α4 helix rolling, in which the ligand remains free to enter or exit the open state. The same Locally Closed conformation becomes Globally Committed specifically at the TNRP (red line) — a single structure acquiring irreversible kinetic status, not a transition to a new structure. Committed Closed marks the subsequent, genuinely distinct structural transition at the end of TB, when rupture of the His-54···Asp-197 hydrogen bond reduces the downfield spectrum to two resonances (His-103, His-49). ***c***, Superimposed ^1^H downfield spectra from the TDB time course (spectrum 1, blue; 2, magenta; 4, green; 6, red; 8, cyan; 10, orange; 12, black), identifying the His-269 and His-54 hydrogen-bonding networks as the most sensitive probes of, respectively, the catalytic triad itself and the region connecting the lid domain to the enzyme core; arrows indicate the progressive re-broadening of His-269 (red) and the chemical-shift trajectory of His-54 (blue) as the connecting hydrogen bond is destabilized. ***d***, Superimposition of the free-enzyme (open) and TDB-endpoint (Globally Committed) ^1^H downfield spectra: the near-identical, spectrally degenerate appearance of these two states is resolved only through the time-course itself, confirming them as kinetically, rather than spectrally, distinct. TNRP, Temporal Non-Return Point; TDB, Time-Dependent Binding; TB, Tight Binding.

The ^1^H downfield time series (Fig. 3a), acquired at the same 4-hour intervals as the ^19^F channel, isolates two sensitive, independent probes of this process: His-269 and His-54. Z9182 binds within the allosteric pocket, ∼18 Å from the catalytic triad — a genuine long-range input, not a direct contact — yet reaches the active site almost immediately: His-269 sharpens within the NMR dead time, right from encounter complex formation, the earliest detectable sign of allosteric engagement. This input is structurally routed through the lid domain via Switch 1 (hub: Asp-197; His-54⇌Arg-57) and Switch 2 (hub: His-272; Arg-57⇌His-121) to drive the rolling motion of helix α4, reaching His-54 (Fig. 3b); consistent with the population-exchange principle established above, the ∼50-hour timescale reflects not the duration of this routing itself, but the rate at which the molecular population commits to this transition — His-269’s re-broadening and His-54’s bond-geometry redistribution are therefore direct readouts of the same, shared population shift, evolving simultaneously rather than through a slow, sequential relay with a measurable lag between steps. Over the following ∼50 hours, His-269 progressively re-broadens toward its apo-enzyme baseline linewidth, while His-54 shows a complementary pattern: its chemical shift and linewidth both change continuously, with the peak partially splitting into two distinguishable components at some time points (Fig. 3c), reflecting exchange between two discrete His-54···Asp-197 hydrogen-bond geometries — a shorter, more stable bond and a longer, less favorable one — in the slow-to-intermediate regime on the NMR timescale, with the less stable geometry progressively growing at the expense of the more stable one over TDB. The ^1^H channel identifies the TDB endpoint directly: both His-269’s re-broadening and His-54’s bond redistribution plateau at ∼50 hours, with no further change thereafter, marking completion of the Globally Committed state — the TNRP at which hysteresis locks in, not as a separate step following commitment, but as commitment’s own endpoint (Fig. 3b). Throughout the TDB trajectory — from the initial encounter complex, through the Locally Closed intermediate (a genuine structural stage from partial helix α4 rolling, kinetically rather than spectrally resolved), to the final Globally Committed endpoint — the spectrum keeps the same four peaks, with only their positions and widths changing slightly and continuously, such that the Globally Committed endpoint spectrum closely resembles that of the free enzyme; only by tracking the full time-course can these spectrally similar states be identified as distinct and kinetically resolved (Fig. 3d). This same synchronous, dual-nucleus monitoring continues beyond the TNRP into TB, where His-269 and His-54 ultimately disappear altogether as the His-54···Asp-197 hydrogen bond ruptures, marking the genuinely distinct structural transition to the Committed Closed state (Fig. 3b).

This right-panel synchrony directly parallels the ^19^F Pose1/Pose2 equilibration already described above: although the right panel does not itself show a 1:1 ratio, both probes — the ^19^F ligand signal and the ^1^H protein resonances — reach their respective spectral endpoints, marked by the cessation of further observable change, at the same ∼50-hour checkpoint (Fig. 3a). Three independent atomic reporters — one on the ligand (^19^F) and two on the protein (^1^H, His-269 and His-54) — spanning this same ∼18 Å inter-site distance, therefore complete TDB simultaneously. This three-way synchrony is the strongest available evidence against a sequential, relay-propagation mechanism, which would predict a measurable time lag between the ligand-side and protein-side endpoints; none is observed. The TDB phase is therefore best described as a single, global conformational reorganization, in which helix α4 rolling repositions the ligand-binding pocket, the orthosteric active site, and the intervening structural elements concurrently, reaching a kinetically committed state unable to drift back toward the initial, unbound conformational landscape.

In the TB phase, His-269 progressively broadened beyond detection, while His-54 disappeared in parallel through rupture of the His-54···Asp-197 hydrogen bond upon lid closure. The TNRP marks the end of the TDB phase — the non-equilibrium range in which the system transits from the open state toward closure. At this point, Locally Closed becomes irreversible — a kinetic property we term Globally Committed, describing the same structural state rather than a separate structural stage. Over the following weeks, this committed state proceeds to Committed Closed, marked by only two downfield ^1^H NMR peaks, corresponding to His-103 and His-49. Only continuous time-course monitoring can confirm that this final state is genuinely stable, rather than a brief, transient dip in signal. A single, isolated spectrum could not tell a truly locked, weeks-long state apart from a momentary, reversible fluctuation. Together, these findings establish SOB, TDB, and TB as three sequential, interdependent phases of a single continuous binding process, rather than three independent kinetic events. Thermodynamically, the system transits from the classical equilibrium regime governing SOB to the non-equilibrium regime that defines TDB and TB. Correspondingly, the allosteric signaling channel itself transforms: His-269 registers Z9182’s engagement instantly at SOB’s onset, then progressively closes as the cascade advances toward TDB’s TNRP and TB’s kinetic trapping.

### A functional assay independently confirms the TBC framework

Having established, through three independent atomic reporters, that the TDB phase completes at a synchronized ∼50-hour checkpoint, we next asked whether this transition has direct, measurable functional consequences, independent of NMR detection entirely. We pre-incubated hMGL (25 nM) with Z9182 at its IC_50_ (2.2 µM, an 88-fold molar excess over the enzyme) for defined periods (0–75 h) before measuring residual enzymatic activity in the fluorogenic assay established above, alongside an apo (no-inhibitor) control. The apo control showed no time-dependent change in activity, remaining near-fully active throughout. In contrast, hMGL pre-incubated with Z9182 showed a clear, time-dependent loss of activity, declining from a high initial value to a low, stable plateau reached well within TDB, before the TNRP (Fig. 4a).

**Fig. 4.**
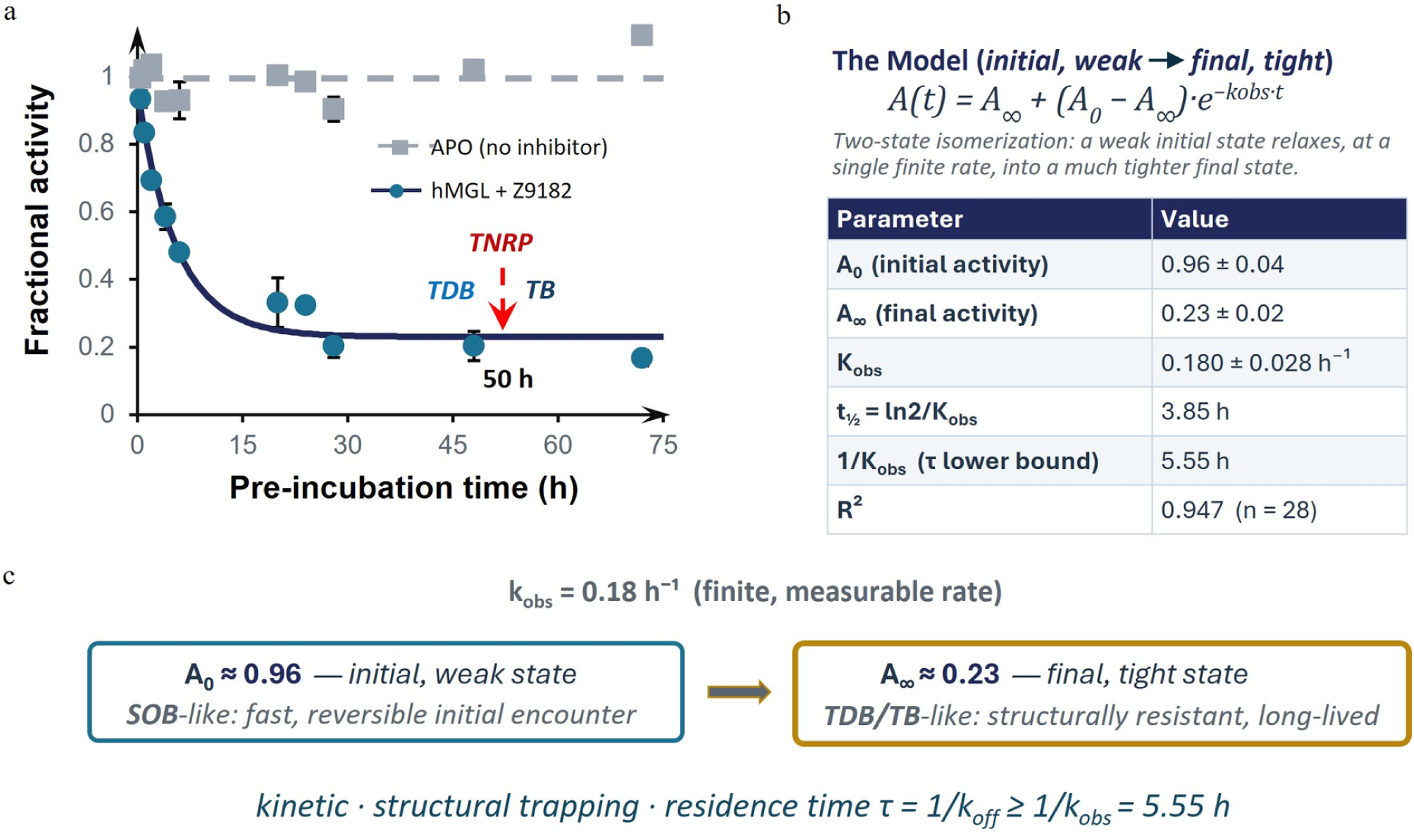
An independent activity assay confirms the TBC framework. ***a***, Residual fractional enzymatic activity as a function of pre-incubation time (0–75 h) for hMGL alone (APO, no inhibitor; gray squares, dashed line) and hMGL (25 nM) pre-incubated with Z9182 at its IC_50_ (2.2 µM; teal circles, solid fit line), an 88-fold molar excess over the enzyme. The APO control shows no time-dependent change; the Z9182-treated sample declines to a stable plateau reached well within TDB, before the TNRP (∼50 h, red arrow), remaining flat through TB. ***b***, The single-exponential, two-state isomerization model fit to the Z9182 time course, with its fitted parameters (A_0_, A_∞_, k_obs_), derived half-time (t_½_), lower-bound residence-time estimate (1/k_obs_), and goodness of fit (R^2^, n). ***c***, Schematic of the two-state kinetic model: an initial, weak-inhibition state (A_0_, SOB-like, fast and reversible) relaxes at a single, finite rate (k_obs_) into a final, tightly-inhibited state (A_∞_, TDB/TB-like, structurally resistant and long-lived), providing a lower-bound estimate of the complex’s residence time. TNRP, Temporal Non-Return Point; TDB, Time-Dependent Binding; TB, Tight Binding; SOB, Slow-Onset Binding.

This behavior was well described by a single-exponential, two-state isomerization model, describing relaxation from an initial, weak-inhibition state to a final, tightly-inhibited state at a single, finite rate (Fig. 4b). The fitted half-time was substantially faster than the ∼50-hour NMR-defined TNRP — not a contradiction, but two distinct milestones within the same cascade: catalytic activity depends on the precise geometric alignment of the catalytic triad and is lost as soon as this alignment is sufficiently perturbed, consistent with His-269’s sharpening within the NMR dead time at the earliest onset of SOB, whereas the TNRP marks completion of the full, gradual structural transition tracked by the continuous His-54 bond-geometry redistribution. More generally, kinetics captures how quickly the local, catalytic-triad-specific geometry needed for function is lost, while structure captures how quickly the global, population-level reorganization culminating in helix α4’s full closure accumulates; because local rearrangements are consistently faster than the large-scale motions they precede, these two rates diverge rather than coincide. The fluorogenic assay therefore reports on the loss of catalytic competence early in the cascade, while NMR tracks the cascade’s full structural completion; k_obs_ accordingly provides a lower bound on residence time, reflecting this earlier functional milestone rather than the final, irreversible structural endpoint (Fig. 4c). This assay does not independently confirm the specific ∼50-hour TNRP checkpoint — its kinetics report on an earlier, distinct structural milestone — but it does provide independent, NMR-free evidence for the broader phenomenon underlying TBC: residence time engineered through structural isomerization, not tighter initial binding, validating TBC as a genuine kinetic phenomenon rather than an NMR-specific artifact, and showing that it can be detected using only a standard enzymatic assay, without specialized NMR or structural biology infrastructure.

Together, these four lines of evidence — signaling, structure, kinetics, and thermodynamics — do not merely change with time independently; they form a single causal chain, in which signaling (reported by His-269) triggers the structural reorganization (helix α4 rolling, His-54’s bond-geometry redistribution), which produces the kinetic consequence (loss of catalytic activity), ultimately setting the thermodynamic outcome (Fig. 5). Of these four, real-time NMR directly and simultaneously captures three — signaling, structure, and thermodynamics — within a single, continuous experiment; kinetics is confirmed independently by the separate fluorogenic assay described above. This convergence reveals a deeper principle: the thermodynamics dimension itself resolves into two independent quantities. The internal, intra-complex balance between bound conformers is governed by a shallow, nearly symmetric energy landscape and settles toward a 1:1 population ratio; the external binding equilibrium, by contrast, is governed by an entirely separate, far higher barrier to escape, and is lost permanently upon entering TDB. In other words, how fast the complex can escape has nothing to do with how its internal populations are balanced. Kinetics, not thermodynamics, governs residence time throughout TBC — even inside the trapped state.

**Fig. 5.**
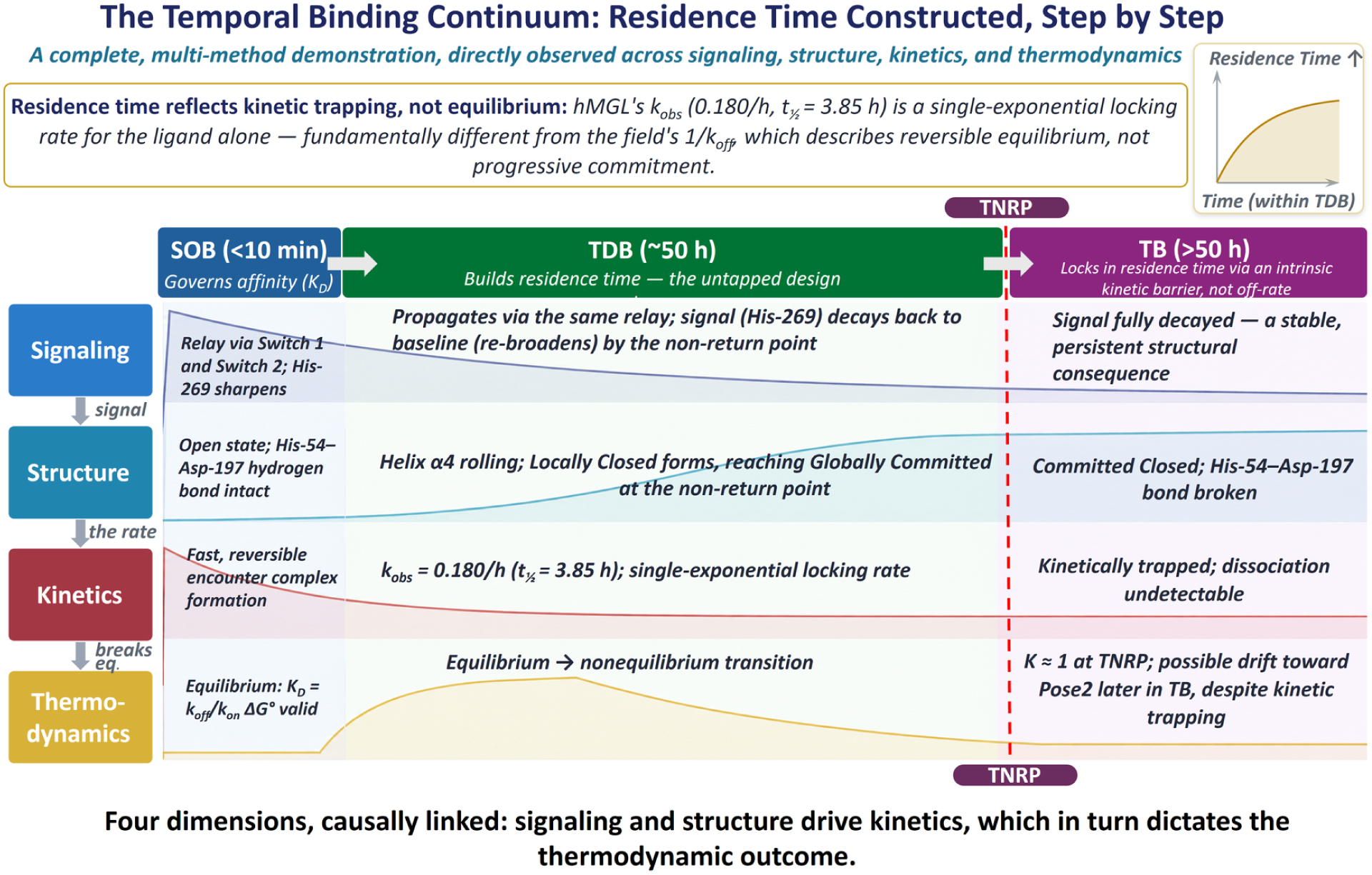
Four mechanistic dimensions across the three phases of the temporal binding continuum. Signaling, structure, kinetics, and thermodynamics (rows) are evaluated across SOB, TDB, and TB (columns), the sequential phases of hMGL engagement by Z9182; column headers state each phase’s characteristic timescale and governing parameter or behavior. Labeled arrows at left indicate the causal chain linking rows: signaling onset triggers the structural rolling motion (signal), which sets the kinetic locking rate (the rate), which in turn fixes the thermodynamic outcome (breaks eq.) — summarized at bottom. The His-269 signal sharpens abruptly at SOB onset via the Switch 1/Switch 2 relay, then progressively decays as it re-broadens toward baseline by the TNRP, remaining fully decayed through TB. Structure progresses from the open state, through helix α4 rolling and the Locally Closed intermediate, reaching Globally Committed at the TNRP, to the final Committed Closed state in TB. Kinetics is governed by a single-exponential locking rate (k_obs_ = 0.180/h; t_½_ = 3.85 h, boxed above), fundamentally distinct from the field’s reversible 1/k_off_ metric, as illustrated by the inset residence-time curve (top right); the complex becomes kinetically trapped byTB, with dissociation occurring only via a very slow k_off_, consistent with the rare-escape behavior of the TB state. Thermodynamics transitions from classical equilibrium (K_d_ = k_off_/k_on_) during SOB to a nonequilibrium regime during TDB, converging toward K ≈ 1 (ΔG° ≈ 0) by the TNRP — distinct from the overall binding equilibrium, which is lost upon entering TDB and does not return — with a potential further drift toward Pose2 during TB, still detected in some replicates. These curves and annotations are illustrative of the directly observed pattern, not continuously measured functions. The dashed vertical line marks the TNRP, the ∼50-hour transition at which the system becomes kinetically committed. Values are derived from the experiments described in the Results (fluorogenic kinetics, real-time dual-nucleus ^1^H/^19^F NMR), demonstrating that residence time is not a fixed property but is constructed progressively across this cascade. TNRP, Temporal Non-Return Point; SOB, Slow-Onset Binding; TDB, Time-Dependent Binding; TB, Tight Binding; K_d_, dissociation constant; k_obs_, observed rate constant; t_½_, half-time; ΔG°, standard free-energy change; K, equilibrium population ratio.

### Reciprocal ligand-addition order produces distinct, order-dependent conformational trajectories

The TDB and TB phases characterized above establish that Z9182 binding at the allosteric site propagates a structural signal to the orthosteric site. However, whether orthosteric-site engagement reciprocally influences the allosteric environment, and whether the direction and temporal evolution of this communication depend on the order of ligand recognition, remained uninvestigated. This question has direct relevance to mechanism-driven drug discovery, where combining allosteric and orthosteric inhibitors targeting distinct sites on the same protein represents an important strategy under investigation for addressing drug resistance and suboptimal therapeutic responses. A clinically relevant example is BCR::ABL1 inhibition in chronic myeloid leukemia, where the allosteric myristoyl-pocket inhibitor asciminib has been evaluated in combination with ATP-competitive tyrosine kinase inhibitors, including imatinib, nilotinib, and dasatinib^26–28^. These clinical studies demonstrate the therapeutic interest in combining inhibitors that engage distinct sites and mechanisms of action, although their efficacy and tolerability remain important considerations. Importantly, such combination strategies have primarily focused on which binding sites to engage, whereas the potential influence of the sequence of ligand recognition on the resulting conformational state remains an additional, largely unexplored mechanistic variable. We therefore investigated this possibility using reciprocal ligand-addition experiments with Z9182 and AM10212, introducing the allosteric and orthosteric ligands to hMGL in both possible sequences: Z9182 first, then AM10212 (allosteric-first, A→O), and AM10212 first, then Z9182 (orthosteric-first, O→A), with the second ligand introduced within seconds of the first, yielding identical final compositions (hMGL, Z9182, and AM10212 at 100 µM each, 1:1:1) under otherwise identical conditions.

We monitored this by ^19^F NMR continuously at 4-hour intervals throughout TDB (∼50 h) — the same protocol established for the single-ligand experiment — with three additional, later time points at 56 h, 528 h, and 720 h; Fig. 6a displays three representative windows from this full time course (0–4 h, 20–24 h, 44–48 h), comparing both binding-order sequences against the Z9182-alone reference. The critical divergence concerned a single, final peak (Pose2): for A→O, this peak was never detected, even by 44–48 h; for O→A, it emerged and continued to grow throughout the window.

**Fig. 6.**
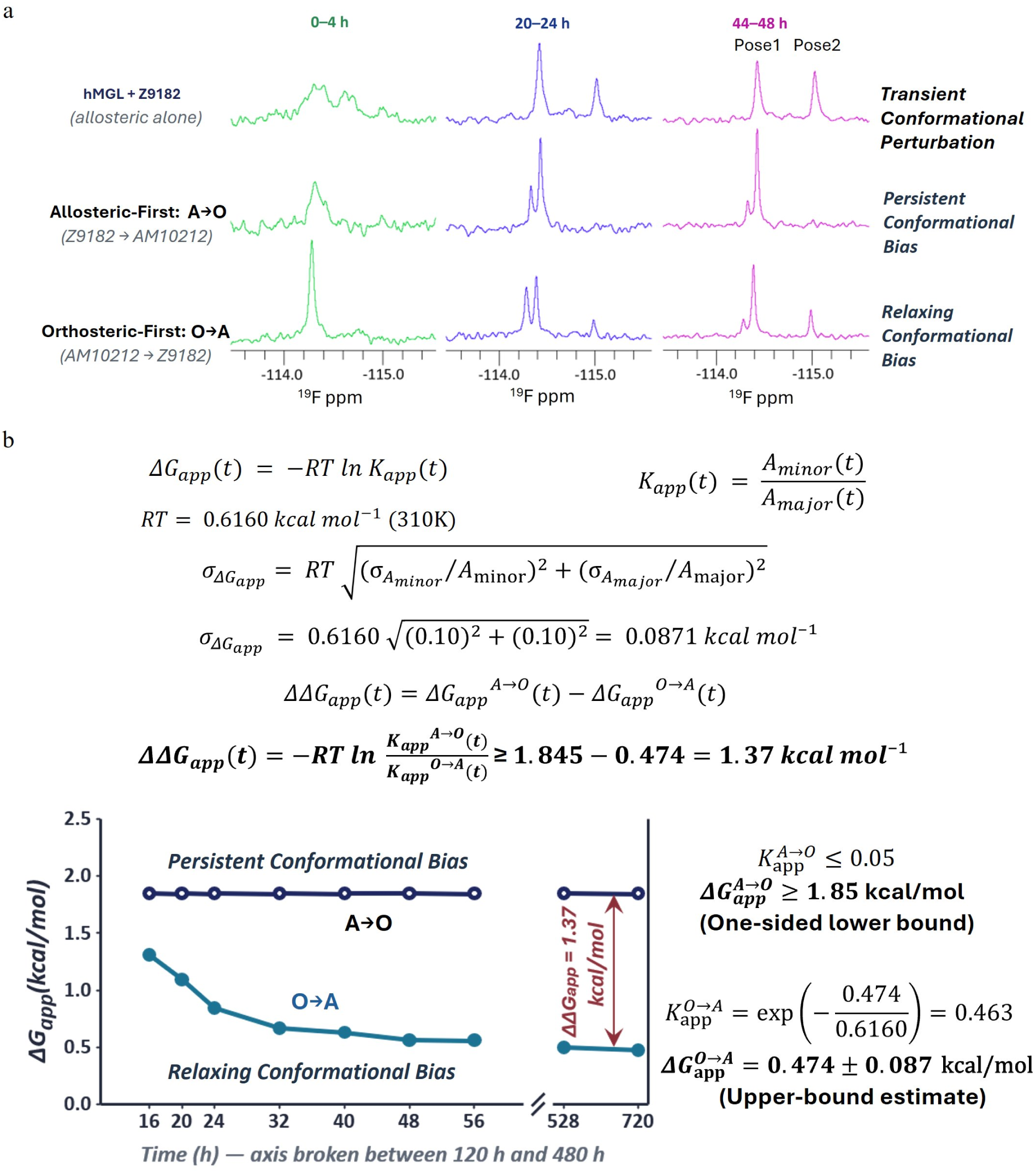
Reciprocal ligand-addition order produces distinct, order-dependent conformational trajectories. ***a***, Real-time ^19^F NMR spectra at three time windows (0–4 h, 20–24 h, 44–48 h) comparing three conditions: hMGL + Z9182 alone (top; 0–4 h, multiple overlapping, unresolved intermediate resonances; 20–24 h, resonances separate into two sharp peaks; 44–48 h, ∼1:1 Pose1/Pose2 distribution — a transient conformational perturbation, fully resolved); allosteric-first (A→O, Z9182→AM10212; middle; 0–4 h, single broadened peak; 20–24 h, resolves into two sharp intermediate peaks; 44–48 h, no further Pose2 peak detected — a persistent conformational bias); and orthosteric-first (O→A, AM10212→Z9182; bottom; 0–4 h, single sharp encounter-complex peak; 20–24 h, resolves into two sharp intermediate peaks; 44–48 h, Pose2 emerges and continues to grow — a relaxing conformational bias). ***b***, Quantification of this order-dependent divergence as a population-derived apparent free-energy difference. K_app_(t) = A_minor_(t)/A_major_(t) is the apparent minor-to-major bound-pose integrated-area ratio, not an independently measured equilibrium constant; ΔG_app_(t) = −RT ln K_app_(t) (RT = 0.6160 kcal/mol, 310 K; the thermal energy term, distinct from the residence time RT used elsewhere in this paper), with uncertainty propagated from ±10% relative uncertainty on each integrated peak area. A signal below the 5% detection threshold is treated as censored, not as a measured zero population: the A→O minor resonance remained below this threshold throughout, giving K_app_^(A→O)^ ≤ 0.05 and a one-sided lower bound, ΔG_app_^(A→O)^ ≥ 1.85 kcal/mol. At the final measured time point (720 h), K_app_^(O→A)^ = 0.463, giving ΔG_app_^(O→A)^ = 0.474 ± 0.087 kcal/mol, reported as an upper-bound estimate since the ratio was still approaching 1:1. The resulting order-dependent apparent free-energy difference, ΔΔG_app_(t) = ΔG_app_^(A→O)^(t) − ΔG_app_^(O→A)^(t), is ≥ 1.37 kcal/mol at this endpoint; because the A→O value is constrained by the detection threshold rather than independently measured, a conventional symmetric uncertainty cannot be assigned to this bound, and its eventual equilibrium value remains unresolved. Plot shows ΔG_app_ versus time (16–56 h, then 528–720 h; axis broken between 120 h and 480 h, no data in this range) for A→O (open circles; persistent conformational bias) and O→A (filled circles; relaxing conformational bias).

We quantified this divergence as a population-derived apparent free-energy difference between the resolved states (Fig. 6b), defining K_app_(t) as the apparent minor-to-major bound-pose integrated-area ratio — not an independently measured equilibrium constant — from which ΔG_app_(t) = −RT ln K_app_(t) follows (RT = 0.6160 kcal/mol at 310 K; here, RT denotes the gas constant times absolute temperature, not to be confused with the residence time, also abbreviated RT, discussed elsewhere in this work). At the final time point (720 h), K_app_^(O→A)^ = 0.463, giving ΔG_app_^(O→A)^ = 0.474 ± 0.087 kcal/mol; because this ratio was still moving toward 1:1, this value is reported as an upper-bound estimate, not a converged thermodynamic constant. Conversely, because the A→O minor resonance remained below the 5% detection threshold throughout the full one-month window — treated as censored, not as a measured zero population — K_app_^(A→O)^ ≤ 0.05, giving a one-sided lower bound, ΔG_app_^(A→O)^ ≥ 1.85 kcal/mol. Using the central O→A estimate, the resulting 720-h order-dependent apparent free-energy difference, ΔΔG_app_ = ΔG_app_^(A→O)^ − ΔG_app_^(O→A)^, is ≥ 1.37 kcal/mol. This is a one-sided lower bound on the measured-time-point contrast based on the A→O detection limit; a conventional symmetric uncertainty cannot be assigned to this contrast because the A→O value is constrained by the detection threshold rather than independently measured. Thus, although the direction and minimum magnitude of the apparent asymmetry at 720 h are supported by the present measurements, its exact magnitude and eventual equilibrium value remain unresolved. As with the single-ligand Pose1/Pose2 balance (Fig. 5), this ΔΔG_app_ is an internal, intra-complex apparent quantity — reflecting the relative population of bound conformers — not a direct measure of the external kinetic barrier to dissociation that governs residence time. Whether this internal asymmetry also translates into a corresponding difference in the external kinetic trapping of either binding-order sequence remains an open question, not addressed by the present measurements.

These reciprocal ligand-addition experiments reveal ligand-order-dependent conformational path dependence in hMGL: despite identical final molecular compositions and experimental conditions, the sequence of initial ligand recognition produces markedly different temporal distributions of enzyme-bound conformational states. These differences are inconsistent with a history-independent occupancy model in which the observed bound-state distribution is determined solely by final ligand composition, independent of the preceding binding history. In the allosteric-first sequence (A→O), Pose2 remained below the detection threshold at all sampled time points throughout the observation period, indicating a persistent, strongly biased bound-state distribution. In contrast, the orthosteric-first sequence (O→A) produced a progressively increasing Pose2 population that had not reached the approximately 1:1 Z9182-alone reference distribution by 720 h, indicating a slowly relaxing, history-dependent population bias. We describe this phenomenon as ligand-order-dependent conformational memory within the ligand-bound system, reflecting the persistence or gradual relaxation of conformational population distributions following different ligand-addition sequences.

These findings extend the Temporal Binding Continuum by identifying the sequence of initial ligand recognition as an additional determinant of the subsequent conformational trajectory, providing evidence consistent with reciprocal allosteric coupling between the orthosteric and allosteric sites. Thus, ligand engagement at either site can influence the subsequent evolution of the coupled protein–ligand conformational ensemble, although the resulting temporal responses are asymmetric. In the context of the co-evolution of allosteric signaling, protein structure, binding kinetics, and thermodynamics, ligand-recognition history emerges as an additional dimension shaping the temporal evolution of protein–ligand interactions. More broadly, our findings support an expanded Temporal Binding Continuum framework in which ligand binding is understood not as a static molecular recognition event, but as a temporally evolving and multidimensionally coupled process whose subsequent conformational trajectory is influenced not only by ligand identity and binding properties, but also by the sequence of initial molecular recognition.

## Discussion

Our findings provide, to our knowledge, the first continuous, atomic-resolution observation of a complete ligand-binding trajectory — from initial encounter to final kinetic lock-in — within a single experiment, on a single sample, using the same atomic reporters throughout, and independently corroborated by a functional enzymatic readout. This directly demonstrates something the field has previously only theorized or reconstructed indirectly: whether the classically inferred phases of ligand binding — encounter, isomerization, lock-in — constitute one continuous physical process or merely a convenient description assembled from separately measured steps. The temporal binding continuum (TBC) framework we introduce here answers this question directly, and does so through a genuinely orthogonal convergence of evidence: structural (a single, lid-gated cavity established across the 24+ independently solved hMGL structures currently available), computational (docking-predicted binding poses), kinetic (non-competitive inhibition), spectroscopic (dual-nucleus ^1^H/^19^F synchrony), and functional (a fluorogenic activity assay whose faster kinetics mark an earlier milestone within the same cascade — loss of catalytic competence — that NMR tracks through to full structural completion). This dual-nucleus agreement builds on an earlier, ligand-only finding: Z9182’s own ^19^F resonances resolve into two poses that interconvert toward a stable population ratio by the TNRP (Fig. 2). No single method carries this conclusion alone; its strength lies in the convergence itself. Allosteric signaling, structure, kinetics, and thermodynamics do not merely change with time in this cascade — they co-evolve as a single, coupled process.

This convergence distinguishes our approach from the most directly comparable prior work, in which structural snapshots of an encounter-to-closed transition were assembled from engineered point-mutant crystal structures, each independently solved to “freeze” a different presumed stage of the pathway^29^ — a reconstruction from discrete, separately obtained states, not a continuous observation of one trajectory. Our dual-nucleus NMR approach instead tracks the same sample continuously, with the synchrony between the ligand-side and protein-side endpoints providing a direct, falsifiable test against sequential relay-propagation, one no snapshot-based reconstruction could ever perform, and one our own data unambiguously satisfy (Fig. 3a). This distinction extends to classical theoretical frameworks as well. The concerted (MWC) and sequential (KNF) allosteric models describe how ligand occupancy shifts a population between pre-existing conformational states at equilibrium, but neither predicts, nor was formulated to describe, a non-equilibrium kinetic trajectory of the kind reported here. Our use of “conformational memory” is similarly distinct from classical hysteretic enzymes and enzyme memory, which describe a transient, second-to-minute lag arising from repeated turnover of a single substrate class^15,16^; the phenomenon reported here instead persists, within our observation window, for weeks to months following a single, one-time engagement by two pharmacologically distinct ligands.

The central mechanistic finding directly confirms, in real time and with an actual ligand, the same Switch 1/Switch 2 pathway previously inferred only from static, discrete comparisons of open and closed crystal structures — and in doing so, reconceptualizes the hMGL lid domain’s functional role. Rather than a passive steric gate, our data show the lid domain actively transducing an allosteric signal over time: His-269 registers Z9182’s engagement within the NMR dead time. This engagement operates at two levels simultaneously — a global selection of the open conformer, and a local narrowing of His-269’s own conformational ensemble within the catalytic triad. This input then propagates through the Switch 1/Switch 2 relay to drive helix α4 rolling (Fig. 3b), with the resulting structural commitment tracked continuously through the His-54···Asp-197 bond-geometry redistribution over the ∼50-hour TDB phase, culminating in an irreversible, structurally distinct closed state over subsequent weeks. Notably, His-269’s role is that of an initiating sensor rather than a sustained transducer: its sharpening is pulse-like and essentially immediate, occurring within the NMR dead time at the moment of ligand recognition, whereas its subsequent re-broadening back toward the apo-enzyme baseline is gradual and proceeds synchronously with His-54’s progressive bond-geometry redistribution, both plateauing together at the ∼50-hour TDB endpoint (Fig. 3a, c) — consistent with the broader structural principle that fine conformational tuning of a largely pre-organized catalytic triad is often still required upon ligand recognition to reach the precise arrangement needed for catalysis^35^: His-269’s initial sharpening reflects this tuning at the moment of recognition, while its gradual re-broadening, paced together with His-54’s own evolution, reflects that the tuning is progressively relaxed as the lid closes, with both signals completing in step at the TNRP. This real-time, dual-site observation is, to our knowledge, without precedent at this timescale: real-time NMR is conventionally applied to processes in the k_ex_ < 1 s^−1^ (seconds) regime^36^, with reported dual-site allosteric communication in comparable systems occurring on still faster timescales (e.g., 3 ms for the KIX domain of CREB-binding protein^37^), whereas His-269 and His-54 here provide synchronized readouts of signaling and structure unfolding together over hours to weeks — directly at the pharmacologically relevant timescale for drug residence time and dosing intervals, many orders of magnitude slower than conventional real-time NMR studies of allosteric communication. This difference likely reflects the scale of the underlying motion: the faster-exchanging systems involve comparatively local, side-chain-level rearrangements, whereas the lid-to-triad signal here culminates in a large-scale, whole-helix rolling motion that physically closes over the active site — the same slow timescale within which kinetics and two independent thermodynamic quantities also evolve, together constituting the four-dimensional co-evolution at the heart of this work. This is consistent, in general biophysical terms, with the established principle that larger-scale conformational motions encounter greater internal friction and correspondingly slower kinetics than small, local rearrangements^30^, though we are not aware of a study specifically deriving this timescale from lid size in lipases; the connection offered here is a general inference from protein-dynamics theory, not a lipase-specific prediction. This specific molecular mechanism — His-269’s initial registration, propagation through the Switch 1/Switch 2 relay, and culmination in the His-54···Asp-197 closure — is the concrete, atomic-level instantiation of the general SOB→TDB→TB progression summarized in Fig. 7.

**Fig. 7.**
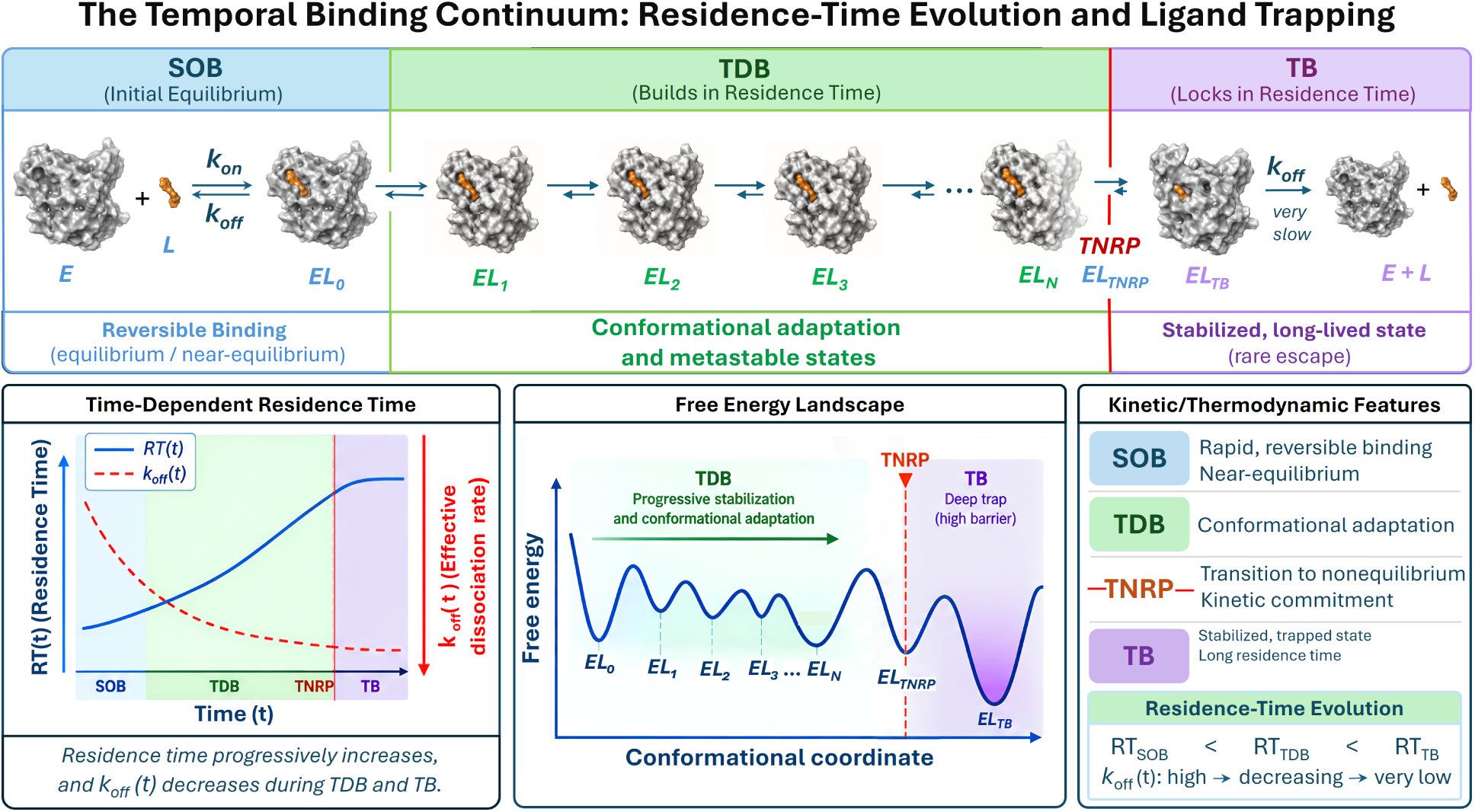
The temporal binding continuum: residence-time evolution and ligand trapping. Top: the three sequential phases of ligand engagement — SOB, TDB, and TB — shown as a single molecular trajectory, from free enzyme and ligand (E + L) through an initial encounter complex (EL_0_, reversible equilibrium) and a progression of metastable, conformationally adapting states (EL_1_, EL_2_, EL_3_, …, EL_N_, EL_TNRP_) to a kinetically trapped, long-lived complex (EL_TB_), from which dissociation back to free enzyme and ligand (E + L) remains possible but occurs only via a very slow k_off_, consistent with the rare-escape behavior of the TB state. The vertical dashed line marks the TNRP, the point at which the population-averaged signals reach their stable, Globally Committed value and the system can no longer equilibrate back to its initial ensemble — with EL_TNRP_ denoting this same transition point along the trajectory, rather than an individually resolved intermediate species; full kinetic locking into the final Committed Closed state continues to develop over the following weeks of TB. Bottom left: schematic time course of residence time (RT(t), solid) and the effective dissociation rate (k_off_(t), dashed), illustrating that a single, time-invariant k_off_ cannot describe this evolving, multiphase trajectory. Bottom center: schematic free-energy landscape along the conformational coordinate, showing progressive stabilization across sequential metastable states during TDB, followed by a high kinetic barrier at the TNRP leading to the deep, stabilized TB well. Bottom right: key kinetic and thermodynamic features distinguishing each phase, and the overall relationship RT_SOB_ < RT_TDB_ < RT_TB_ and k_off_(t): high → decreasing → very low. All molecular renderings and curves are schematic illustrations of the conceptual framework, not directly measured structures or continuous functions. TNRP, Temporal Non-Return Point; SOB, Slow-Onset Binding; TDB, Time-Dependent Binding; TB, Tight Binding; k_off_, dissociation rate constant; RT, residence time.

This has a direct and, we believe, previously undescribed implication for the residence-time concept itself. The field’s standard formulation treats residence time as a fixed property of the bound complex, RT = 1/k_off_, measured once binding has occurred, a framework recently extended to include ligand trapping as a fourth limiting mechanism alongside lock-and-key, induced fit, and conformational selection^31^, but one that still treats the trapped state as a static endpoint rather than a constructed process. Our data show instead that the kinetic barrier to dissociation is not present from the moment of binding but is actively constructed, in sequential, mechanistically distinct phases (SOB, TDB, TB), each directly observed rather than inferred — formalized in the phenomenological kinetic model of the TBC (see Methods) in which residence time is the cumulative product of these sequential barriers, explicitly time-dependent rather than a single constant extracted from one dissociation curve. Fig. 7 presents this concept in its most general, technology-independent form, consolidating the SOB→TDB→TB progression, the TNRP, and the resulting residence-time evolution into a single conceptual synthesis, in which the effective dissociation rate k_off_(t) itself progressively decreases — from a high initial value, through TDB, to a very low value by TB — directly visualizing why a single, time-invariant k_off_ cannot capture this evolving trajectory. We searched extensively for this specific formulation across the foundational residence-time literature and the most recent (2025–2026) comprehensive reviews, including the published consensus from a 2025 international workshop dedicated to the current state and future directions of drug-target binding kinetics^32^, and found no prior description of residence time as a progressively constructed, multi-phase quantity directly observed within a single experiment. We therefore propose the TBC framework as a new concept for understanding drug-target residence time, for which the present work provides direct, mechanistic proof of concept in one system.

Our reciprocal binding-order experiment extends this framework to a more complex system: hMGL retains a quantifiable, thermodynamically bounded record of which site — allosteric (Z9182) or orthosteric (AM10212) — was engaged first, with A→O (allosteric-first) engagement establishing a persistent conformational bias and O→A (orthosteric-first) engagement instead showing a relaxing conformational bias — together reflecting a ligand-order-dependent conformational memory within the bound system. This asymmetry is inconsistent with a static occupancy model, under which both binding orders would be expected to converge on the same endpoint, and instead establishes binding order itself as a previously unrecognized determinant of the final conformational state — with direct relevance to combination regimens involving both allosteric and orthosteric agents against a shared target, a strategy already in clinical use for restoring drug efficacy against resistant disease. This introduces ligand-recognition history as an additional determinant of conformational commitment, providing a broader mechanistic perspective on allosteric modulation and ligand-induced conformational trapping. This experimentally validates the core mechanism recently proposed on theoretical grounds — that allosteric engagement can produce bidirectional, population-shift-based cooperativity^33^ — providing, to our knowledge, the first direct experimental demonstration of this conformational effect; whether this specific population shift also modulates orthosteric residence time, as the same theoretical framework further proposes, remains to be tested directly.

Together, these findings — the sequentially constructed residence-time continuum (Fig. 7) and the reciprocal conformational memory (Fig. 6) — define a new design axis for drug discovery: engineering the escape route, not just the bind. Both rest on the same phenomenological kinetic foundation introduced in Methods, in which residence time emerges from time-dependent redistribution among bound states rather than from a single, fixed dissociation rate. Five concrete directions follow: two from the continuum itself, two from the memory effect it makes possible, and one from the integrated methodology itself, each described in detail below.

First, screening for irreversibility, not conventional, k_off_-based kinetic screening: unlike SPR/BLI methods, which report a single, equilibrium-adjacent dissociation rate without distinguishing slow-reversible from genuinely irreversible binding, our fluorogenic activity assay shows that a simple, time-dependent inhibition measurement (k_obs_, t_½_) directly tracks the barrier to escape as it grows over time (Fig. 4) — a feature no single-timepoint measurement, however sensitive, could reveal. This independently reproduces the same two-state isomerization kinetics captured by NMR. Although the two methods differ markedly in their absolute conditions — equimolar hMGL and Z9182 at 100–150 μM for NMR, versus an 88-fold molar excess of Z9182 over 25 nM enzyme for the kinetic assay — this does not undermine the comparison: given Z9182’s 2.2 μM IC_50_, the NMR regime drives initial complex formation to near-saturation (∼86–89% bound), whereas the kinetic assay begins from only ∼50% initial equilibrium occupancy (Z9182 at exactly 1× its IC_50_); the assay’s no-dilution design — which avoids disrupting the still-forming complex at early time points — allows the same slower, genuinely kinetic redistribution toward the tightly-bound state, captured directly by NMR, to manifest as the observed time-dependent activity loss rather than reflecting residual binding equilibration. On its own, however, this kinetic signature is mechanistically ambiguous: an identical single-exponential activity-loss curve would also result from classical, static tight-binding inhibition or an unusually slow-onset but otherwise conventional high-affinity complex, neither requiring any ongoing structural change. Because Z9182 is present at exactly its IC_50_ (2.2 µM, far from a saturating excess), this ambiguity is tractable on kinetic grounds alone, independent of the NMR evidence: simple reversible equilibrium binding predicts a bound fraction that approaches, and then remains at, ∼50% — it has no mechanism to increase further once equilibrium is reached. The observed plateau, however, corresponds to A_∞_ ≈ 0.23 (∼77% inhibition), substantially exceeding this equilibrium ceiling, while the initial activity (A_0_ ≈ 0.96) remains near-maximal at the earliest time point rather than dropping immediately toward 50%. Both observations indicate that the inhibited fraction continues to accumulate well beyond what passive, instantaneously-equilibrated occupancy can explain, consistent with a bound complex that is initially only weakly inhibitory and progressively converts, over hours, into a tightly bound, slowly-reversible state. It is the NMR data specifically — directly resolving His-269’s sharpening and His-54’s progressive bond-geometry redistribution — that rules out these simpler alternatives and establishes that a genuine, structurally distinct conformational transition underlies the observed kinetics. Because this functional readout reports on an earlier, local milestone rather than the full structural lock-in, the pharmacologically relevant consequence — loss of catalytic competence — is established well before the complex becomes fully, irreversibly kinetically trapped, a distinction directly relevant to interpreting a drug’s functional onset relative to its true residence time. Such pre-incubation assays could serve as an accessible, high-throughput surrogate for identifying TBC-like trapping compounds across drug targets, distinguishing molecules that trap their target from those that merely bind tightly at t=0 — a concern with real clinical precedent: the inhibitory potency of the anti-Alzheimer’s drug galantamine was historically underestimated by up to 100-fold because standard IC_50_ assays did not account for its slow-dissociation kinetics^31^.

Second, sequence as a designable therapeutic variable: A→O and O→A engagement differ, at the 720-h measured endpoint, by ΔΔG_app_ ≥ 1.37 kcal/mol in this internal conformational memory signature — a measured-time-point bound whose eventual equilibrium value remains unresolved — with no difference in either ligand’s intrinsic affinity — a magnitude comparable to affinity gains routinely pursued in lead optimization. Whether this internal asymmetry also corresponds to a difference in either sequence’s external residence time is an open, testable question in its own right; the principle itself nonetheless has a direct pharmacological consequence, since signal transmission is order-independent while the resulting internal conformational outcome is not — co-administration protocols that specify ligand order could reproducibly steer the bound complex toward a distinct, durable conformational state, a variable current combination-therapy design, focused only on which sites to engage, does not consider. More broadly, because the TBC kinetic trap itself persists independently of continued ligand presence once formed, target engagement can decouple from, and outlast, the drug’s own plasma clearance — a scenario current PK/PD models do not capture — a phenomenon with real clinical precedent — angiotensin-receptor blockade in humans persists after plasma drug concentration reaches zero^34^. A dosing interval shorter than the time required to reach this fully committed state would correspondingly underestimate a compound’s true efficacy, exactly the scenario schematized by the RT(t) curve and free-energy landscape in Fig. 7.

Third, combination itself as a first-class design variable: pairing an allosteric and an orthosteric ligand does not simply add their individual affinities — it can convert a state whose internal conformational populations are balanced (ΔG_app_ ≈ 0 for Z9182 alone, at equilibrium) into one with a durable, lopsided conformational bias (ΔG_app_ ≥ 1.85 kcal/mol, A→O), a shift achieved entirely through conformational coupling, not improved binding-affinity chemistry.

Fourth, a defined structural target for single-molecule trapping designs: because the TB-phase lock is mechanistically pinpointed — rupture of the His-54···Asp-197 hydrogen bond upon lid closure, corresponding to the deep, high-barrier well shown in Fig. 7 — this transition becomes a concrete target for future ligand design; in principle, a single molecule might engineer this same closure directly, without a second, combination partner. This remains a speculative extension, not demonstrated here, though not without precedent: bitopic ligands spanning both allosteric and orthosteric sites have recently been shown to achieve comparable, single-molecule residence-time enhancement with unchanged potency^34^.

Fifth, the integrated, single-experiment methodology itself as a transferable drug-discovery platform: at the core of this approach is real-time, dual-nucleus NMR, which alone captures three of the four dimensions — signaling, structure, and thermodynamics (itself resolving into two independent quantities, as established above) — directly and simultaneously within one continuous experiment, rather than assembled after the fact from separate techniques; kinetics, independently confirmed here by an orthogonal, non-NMR assay, extends this core NMR platform rather than substituting for it. Because of this, the approach could serve as a general diagnostic platform for characterizing candidate compounds at other, mechanistically distinct targets — screening directly, by NMR, for the presence, timescale, and magnitude of TBC-like behavior, conformational memory, or both, without requiring the piecemeal integration of multiple, separately run assays.

We emphasize the appropriately limited scope of these conclusions: the TBC framework and the conformational-memory finding are each demonstrated in a single protein-ligand system, and establishing either as a general principle — rather than a proof of concept in this one system — will require testing in additional, mechanistically distinct targets; the present work provides the experimental methodology and conceptual framework necessary for that broader test. In sum, no account in the current literature has directly observed what we report here: residence time assembled from separate structures^29^, proposed only as theory^33^, classified only as one of four static mechanism types^31^, still derived algebraically from fixed rate constants^34^, or depicted only as a theoretical schematic, never directly observed experimentally, in the field’s own 2026 roadmap^32^. We demonstrate the causal interdependence of the SOB, TDB, and TB phases, with signaling, structure, kinetics, and thermodynamics co-evolving simultaneously — a four-dimensional co-evolution not previously analyzed as one continuous event within a single experiment, in contrast to the field’s prevailing approach of combining separately obtained kinetic, thermodynamic, structural, and cellular-engagement data from distinct techniques and runs. This same architecture also resolves a path-dependence at the heart of allosteric pharmacology, with the order of site engagement determining the resulting conformational outcome, providing direct experimental evidence consistent with reciprocal allosteric coupling between two ligand-binding sites^33^, not merely a theoretical possibility. The value of this conformational-memory signature, and of its quantification as ΔΔG_app_, lies in demonstrating that binding order leaves a measurable imprint on the complex’s structure — not merely transiently biasing which site engages first, but, in at least one direction, committing the system to a persistently distinguishable conformational outcome — and in providing a practical benchmark: similar in magnitude to the affinity gains medicinal chemists routinely target during lead optimization, usable to rank candidate ligand pairs or binding sequences by the strength of memory they induce, independent of whether that memory’s functional consequence has yet been established. Whether the distinguishable Pose1/Pose2 states identified here differ in any pharmacologically consequential property — residual catalytic activity, propensity to progress toward the TB-locked state, or downstream signaling — remains an open, testable question; what this work establishes is that such a difference is measurable and order-dependent in principle, extending the TBC framework’s core insight to a second, independent dimension: the conformational identity of the trapped state itself, not just the kinetics of reaching it. A single principle — kinetics and thermodynamics are genuinely independent, neither reducible to the other — governs every finding reported here: it holds at the moment of initial binding (the classical K_d_/residence-time distinction, Fig. 7), within the trapped state itself (the internal Pose1/Pose2 population balance, Fig. 5), and between binding orders (the conformational-memory asymmetry, Fig. 6), with an external kinetic barrier to escape or commitment operating independently of the internal thermodynamic balance among already-bound states in each case. This reframes the central optimization target for durable target engagement: medicinal chemistry should select for a ligand’s capacity to drive the kinetic locking transition itself, rather than for higher binding affinity alone, since an internal thermodynamic signature — however large or reproducible — is not a valid proxy for residence time, as the two are governed by physically separate barriers. Together, these results establish a three-concept dependency chain: the temporal binding continuum itself, the four-dimensional co-evolution it reveals, and the conformational memory it makes testable in a more complex system — each building directly on the one before it.

## Methods

### Enzyme expression and purification

#### Expression and purification

The expression and purification of recombinant enzyme was performed as previously described^3,4,38^. Here we used the soluble hMGL (sol-hMGL) variant, in which two leucines are substituted for two serines (L169S/L176S).

#### Solubility and stability

These substitutions confer sufficient aqueous solubility without requiring detergents — a critical consideration for this study, since detergent micelles would introduce confounding NMR background signals and risk independently perturbing the native open⇌closed conformational equilibrium under investigation. Equally important, these substitutions prevent protein aggregation and precipitation over the multi-day to multi-week durations required for the real-time NMR experiments and residence-time fluorogenic assays central to this work: an aggregating or precipitating sample would progressively reduce the effective protein concentration, introduce spurious signals from denatured or aggregated species that could be misinterpreted as genuine conformational states, and ultimately undermine the assumption of a homogeneous, single-species solution on which the kinetic models (Fig. 2, Fig. 4) depend.

#### Storage conditions

Enzyme was stored in phosphate-buffered saline (PBS), pH 7.4, at 4 °C under reducing conditions with tris(2-carboxyethyl)phosphine (TCEP; 1–5 mM), maintaining the lid domain regulatory cysteines (Cys-201, Cys-208) in their reduced, free-thiol state throughout; without this precaution, gradual cysteine oxidation over the course of these extended experiments could introduce a confounding, time-dependent redox drift hardly distinguishable in principle from the genuine, ligand-driven conformational cascade this study aims to resolve.

### Molecular docking

#### Docking protocol

As an additional docking exercise, performed to illustrate the two energetically favorable NMR-detected binding poses of the fluorinated analog shown in Fig. 1b (distinct from the virtual-screening docking against PDB 3JW8 described above), Z9182 (Z438019182) was docked into chain B of PDB 3JWE using Glide (Schrödinger Release 2025-3). Chain B was prepared with the Protein Preparation Wizard using default hydrogen-bonding and minimization settings, with preprocessing to cap termini and fill missing side chains; het states were generated with Epik Classic at pH 7.4 ± 2.0. The ligand was prepared with LigPrep using the OPLS4 force field: ionization states were enumerated with Epik Classic at pH 7.0 ± 2.0, salts were removed, tautomers were generated, and single unspecified stereocenters were varied (maximum eight isomers per ligand). A receptor grid was generated around the centroid of the co-crystallized SAR629 molecule occupying the adjacent pocket of chain B, which was excluded from the grid itself; default van der Waals radius scaling (1.0) and partial charge cutoff (0.25) were applied, with no hydrogen-bond or positional constraints imposed. Docking was performed in Glide Standard Precision (SP) mode with flexible ligand sampling, with post-docking minimization applied to up to ten poses per ligand and up to ten poses retained per ligand.

### Fluorogenic Assays

#### Assay conditions

Activity was measured using 4-methylumbelliferyl butyrate (4MC-B; Sigma-Aldrich, CAS 17695-46-4; K_m_ = 132.5 ± 7.4 μM at sol-hMGL) at a fixed concentration of 25 μM ([S]/K_m_ = 0.189). sol-hMGL (200 nM stock) was pre-incubated for 10 min at 37 °C in 0.5% Triton X-100 with 0.8 mM TCEP, then added to each well at 5 nM final concentration. Inhibitors, serially diluted in 1:1 DMSO:PBS (pH 7.4), were assayed in triplicate in 96-well plates. Fluorescence (Ex 355 nm, Em 460 nm) was monitored for 900 s at 20 °C on a PerkinElmer EnVision 2104 multilabel reader; IC_50_ values were determined by nonlinear regression (log[inhibitor] vs. response, variable slope) in GraphPad Prism 10.

### Michaelis-Menten Kinetics Assays

#### Assay conditions

Kinetic experiments used the same fluorogenic substrate and enzyme preparation described above, across twelve substrate concentrations (5–600 μM) and inhibitor concentrations which were selected as two-fold dilution series chosen to span and exceed the IC_50_. sol-hMGL (10 nM) was pre-incubated with inhibitor for 15 min on a plate shaker at room temperature. Initial velocities, extracted from the linear phase of product accumulation, were converted from RFU/s to μM/s using a 4-methylumbelliferone standard curve, and K_m_ and V_max_ —both reported as apparent values — were determined by nonlinear regression in GraphPad Prism 10. Because Z9182’s affinity (IC_50_ = 2.2 μM) is well above the 10 nM enzyme concentration used ([I]/[E] > 50 throughout), tight-binding corrections were not required; competitive and mixed-inhibition models were instead fitted directly to the dataset and compared by statistical model selection in Prism, with Lineweaver-Burk double-reciprocal plots used for mode-of-inhibition visualization and quality control.

### Time-Dependent Inhibition Assay (Fig. 4)

#### Assay conditions

Recombinant hMGL (1 μM) was prepared in PBS containing 0.5% (v/v) Triton X-100 and 1 mM TCEP and incubated at 37 °C for 10 min with shaking. Test compounds were dissolved in DMSO at a stock concentration of 25 mM and diluted to a concentration equal to 40-fold their respective IC_50_ values (Z9182, 88 µM). Three reaction mixtures — compound-treated (hMGL plus test compound), apo-enzyme control (hMGL plus DMSO), and enzyme-free vehicle control (DMSO only, accounting for background fluorescence and nonenzymatic substrate hydrolysis) — were prepared in biological triplicate in low protein-binding microcentrifuge tubes, and PBS was immediately added to adjust the final incubation concentrations to hMGL 25 nM and test compound at its respective IC_50_ (Z9182, 2.2 µM), an 88-fold molar excess over the enzyme. From this point on, the assay was deliberately designed to avoid any dilution of the forming hMGL–inhibitor complex during the incubation period preceding each activity read; the only dilution step — mixing with substrate — occurs at the read itself, with fluorescence measured immediately afterward to prevent dissociation of the complex, particularly at the earliest, still-reversible stages of binding. All samples were incubated at 37 °C for 0.5, 1, 2, 4, 6, 20, 24, 28, 48, and 72 h. At each time point, 150 µL of the incubation mixture was withdrawn and combined directly with 50 µL of 4-methylumbelliferyl butyrate substrate in microplate wells to initiate the enzymatic reaction (final reaction volume 200 µL; hMGL 25 nM, Z9182 at its IC_50_ [2.2 µM], substrate 25 µM, in all enzyme-containing samples). Fluorescence was measured immediately after substrate addition, using the same instrumental settings as the IC_50_ determination assay. Initial reaction rates, calculated from the linear slope of fluorescence vs. time and normalized to the APO control, were fit to a single-exponential decay model in GraphPad Prism 10.0, yielding the kinetic parameters reported in Fig. 4 and a lower-bound estimate of inhibitor residence time.

### ^1^H/^19^F NMR spectroscopy

#### NMR sample preparation

Samples of highly purified recombinant hMGL prepared for NMR binding experiments (500 µL) were 100–150 µM enzyme in 95% H_2_O/5% D_2_O buffer containing 20 mM sodium phosphate and 2–5 mM TCEP, pH 7.4. Ligands were introduced by titration into the hMGL sample from 25 mM stock solutions prepared in DMSO-d6, chosen to minimize background proton signal in the ^1^H protein-observed spectra.

#### ^19^F ligand-observed NMR spectroscopy

1D ligand-observed ^19^F NMR spectra were acquired on a Bruker AVANCE NEO 400 MHz NMR spectrometer equipped with a 5-mm BBF-H-D iProbe configured for broadband ^19^F observation and ^1^H decoupling. Spectra were recorded using the Bruker zgig pulse program with a 90° ^19^F excitation pulse (P1 = 12 µs) and inverse-gated ^1^H decoupling during signal acquisition. Experiments were conducted at 310 K using buffer adjusted to pH 7.4 prior to sample preparation. A relaxation delay of 0.4 s (D1 = 0.4 s) was used to increase scan throughput, allowing 16,738 scans to be accumulated during each 4-h acquisition window. This extensive signal averaging provided sufficient signal-to-noise for reliable detection of the ligand-observed ^19^F resonances while maintaining the temporal resolution required for kinetic measurements.

#### ^1^H protein-observed NMR spectroscopy

1D protein-observed ^1^H NMR spectra were acquired at 700 MHz on a Bruker AVANCE II NMR spectrometer equipped with a 5-mm triple-resonance inverse probe. The sample temperature was maintained at 310 K. Spectra were recorded using the 3-9-19 WATERGATE pulse sequence with pulsed-field gradients and an additional water flipback pulse (Bruker pulse program p3919fpgp) to facilitate detection of weak, exchange-sensitive downfield proton resonances associated with functionally important residues in the hMGL lid domain and catalytic triad. These resonances provide residue-specific reporters of hydrogen-bonding interactions and the conformational environment of the enzyme. The symmetric, binomial-like 3-9-19 composite pulse train was configured to generate an excitation null at the water resonance while retaining efficient excitation of downfield solute resonances. The center of the maximum excitation region was positioned at 13.9 ppm, with a calculated inter-pulse delay of 39 µs for binomial water suppression at 700 MHz. The additional water-selective flipback pulse restores water magnetization toward the longitudinal axis before gradient-based suppression, thereby reducing saturation-transfer-related attenuation of exchangeable proton signals associated with chemical exchange with water and spin diffusion. A short relaxation delay (D1 = 0.1 s) enabled 15,708 scans to be accumulated during each 4-h acquisition window, providing the signal averaging required to detect the weak downfield resonances while maintaining temporal resolution.

#### Spectral processing and chemical-shift referencing

All free induction decays (FIDs) were processed and analyzed using Bruker TopSpin software (versions 4.2.0 and 5.0.0). ^1^H chemical shifts were referenced to sodium 2,2-dimethyl-2-silapentane-5-sulfonate (DSS; 20 µM final concentration), used as an internal reference, whereas ^19^F chemical shifts were referenced to trifluoroacetic acid (TFA; 0.2 mM), used as an external reference. Exponential multiplication was applied to all spectra using line-broadening factors (LB) of 30 Hz for ^1^H NMR and 10 Hz for ^19^F NMR.

#### Temporal coordination of ^1^H and ^19^F NMR measurements

The temporal relationship between protein-observed ^1^H and ligand-observed ^19^F NMR signals was examined using two complementary acquisition arrangements. In sequential experiments, samples were prepared using the same batch of hMGL protein and corresponding ligand stock solutions, and the two NMR measurements were conducted separately under matched experimental conditions and acquisition schedules. For synchronous measurements, a single prepared sample was divided between two NMR tubes, which were placed simultaneously in the 700-MHz and 400-MHz spectrometers for concurrent acquisition of the respective ^1^H and ^19^F time courses. Both approaches yielded highly reproducible temporal profiles of ligand-binding evolution and associated protein conformational changes. Synchronous acquisition additionally enabled direct temporal comparison of the protein-observed and ligand-observed NMR signals under matched sample-preparation conditions.

#### Reciprocal ligand-addition experiment

In each experiment, the first ligand stock solution was added directly to the hMGL-containing NMR sample at a 1:1 molar ratio relative to the enzyme, followed by rapid mixing. Within seconds, the second ligand was added, and the sample was rapidly mixed again. The final samples contained hMGL, Z9182, and AM10212 at 100 µM each (1:1:1 molar ratio) in a total volume of 500 µL. The two ligand-addition sequences were performed under identical final experimental conditions, differing only in the order of ligand addition: Z9182 followed by AM10212 (A→O) or AM10212 followed by Z9182 (O→A). Immediately after the second ligand addition and mixing, the sample was placed in the NMR spectrometer, and sequential ^19^F NMR acquisition was initiated.

Both sequences were monitored using identical acquisition schedules. During the initial approximately 50-h period, consecutive 4-h ^19^F NMR acquisition windows were collected. Additional 4-h spectra were acquired at 56, 528, and 720 h after initiation of the experiment. Corresponding spectra from the two sequences were compared at matched elapsed times to evaluate the effect of ligand-addition order on the temporal evolution and relative population distributions of the two spectroscopically distinguishable enzyme-bound ligand poses.

#### Quantification of bound-pose populations

Integration robustness was assessed by comparing spectra processed using LB = 5 Hz and LB = 10 Hz, applied specifically to validate the integration procedure for the reciprocal ligand-addition experiments. The relative populations of the two spectroscopically distinguishable enzyme-bound ligand poses were determined from the integrated areas of their respective ^19^F resonances. These areas were used to calculate the apparent minor-to-major population ratio and corresponding population-derived apparent free-energy difference, as defined in Fig. 6. A conservative relative uncertainty of 10% was assigned independently to each integrated area for uncertainty propagation.

### Phenomenological kinetic model of the Temporal Binding Continuum

The Temporal Binding Continuum (TBC) is described using a phenomenological sequential multistate binding model in which ligand recognition progresses from an initial Slow-Onset Binding (SOB) complex through Time-Dependent Binding (TDB) states toward a Tight Binding (TB) state:

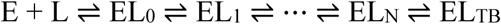

The initial association is characterized by the pseudo-first-order rate constant k_on_[L], whereas dissociation is permitted from each bound state, with the TB state characterized by a substantially lower dissociation rate. The evolving bound-state ensemble is described by a time-dependent dissociation hazard:

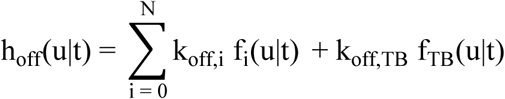

where f_i_(u|t) and f_TB_(u|t) denote the conditional fractions of the ligand-bound population occupying the respective states after an additional time u, given that the ligand remains bound at reference time t. These fractions satisfy:

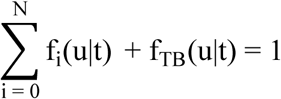

The corresponding survival probability is defined as:

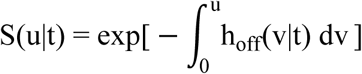

The expected remaining residence time is given by:

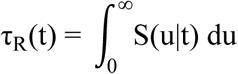

For a single stationary binding state, this relationship reduces to the conventional expression:

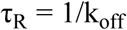

This framework describes residence time (τ_R_, written RT elsewhere in this work) as an evolving ensemble property arising from redistribution among bound states with potentially different dissociation rates. The proposed transition toward the TB state and the associated Temporal Non-Return Point (TNRP) are treated phenomenologically; individual intermediate-state populations, transition rates, and commitment probabilities are not assumed to be experimentally resolved.

## Data availability

All data supporting the findings of this study are available within the article. The raw ^1^H and ^19^F NMR time-course datasets, the fluorogenic activity and Michaelis-Menten kinetic data, and the docking input and output files are available from the corresponding authors upon reasonable request. Crystal structures used in this work are publicly available in the Protein Data Bank under accession codes 3HJU, 3JW8, 3JWE and 3PE6. Compound Z9182 (catalog identifier Z438019182) is commercially available from Enamine Ltd.; AM10212 was synthesized in-house as described in Methods. No custom code was generated; all data fitting was performed in GraphPad Prism 10.

## Acknowledgments

This work was supported by the National Institutes of Health (NIH), National Institute on Drug Abuse (NIDA), through Grants DA009158, DA045020, DA045882, and DA052271 (to A.M.). Additional support for graduate student training was provided through the NIH/NIDA-funded Institutional Training Grant T32 DA055553, under the direction of A.M. (Program Director).

The authors gratefully acknowledge the contributions of graduate students Huixi Li and Dr. Michael Speziale, who participated in this research by conducting enzymatic activity assays and kinetic measurements. Their dedication, efforts, and valuable contributions to the experimental aspects of this project are sincerely appreciated.

The authors also acknowledge the use of ChatGPT (OpenAI) and Claude (Anthropic) as supplementary AI-assisted tools during the preparation and development of this manuscript. These tools were used to provide editorial assistance, refine scientific terminology, improve textual organization, and suggest ways to enhance the clarity, coherence, and presentation of scientific arguments. The scientific concepts and hypotheses, experimental findings, data interpretation, and conclusions were developed and critically assessed by the authors. The authors retain full responsibility for the scientific accuracy, integrity, and content of the final manuscript.

## Author Contributions

S.T., Y.M., and A.M. jointly developed the conceptual framework of the study, contributed to scientific discussions and interpretation, and participated in manuscript revision. S.T. designed, conducted, and interpreted the majority of the experiments and prepared the initial manuscript draft. Y.M. provided the compound library and contributed to the selection and sourcing of Z9182. All authors critically reviewed the manuscript, provided intellectual input, and approved the final version.

